# *De novo* designed proteins can focus immune response to generate broadly neutralizing antibodies to β-Coronaviruses

**DOI:** 10.64898/2026.12.17.774659

**Authors:** Santanu Sasidharan, Paria Sokhanran, Shawn C.C. Hsueh, Pranav Garg, Nobuhiko Tokuriki, Steven S. Plotkin

## Abstract

The ongoing emergence of new viral strains underscores the need for pandemic preparedness and prevention. However, current SARS-CoV-2 vaccines generate immune responses largely toward immunodominant yet variable spike regions, limiting cross-variant breadth and allowing for antigenic escape. An alternative strategy is to redirect immune responses toward conserved, functionally important spike regions, enabling pan-β-coronavirus protection. Toward this goal, we developed AI-Engineered Grafted Immunogen Scaffolds (AEGIS): *de novo*-designed proteins presenting native conformations of two functionally important, transiently accessible, discontiguous epitopes within the highly conserved S2 subunit hinge region. Rabbit immunizations with two designed constructs elicited broadly reactive antibodies that neutralized SARS-CoV-2 lineages, SARS-CoV-1 and MERS-CoV in pseudotyped lentiviral assays. Notably, prefusion-stabilizing 2P substitutions (K986P/V987P) used in mRNA vaccines map to one of these conserved epitopes, potentially diminishing antibody response breadth. These findings demonstrate that computationally designed, epitope-focused immunogens can redirect immune response towards conserved spike regions and elicit broad neutralization across divergent β-coronaviruses.

## Introduction

Pandemics and epidemics highlight the recurring threat posed by emerging viruses^1,22,3^. The repeated emergence of sarbecoviruses (SARS-CoV-1 and SARS-CoV-2), and merbecovirus (MERS-CoV), demonstrates that coronaviruses will continue to challenge global preparedness. Sarbecoviruses circulate in bat reservoirs^4,5^, and undergo frequent recombination^6^ and rapid mutation (∼1×10⁻⁶–2×10⁻⁶ per nucleotide per replication cycle)^7,8^. Documented spillover and spillback in farmed minks^9,10^ raises concern that cross-species transmission could generate new SARS-like variants with pandemic potential. These evolved variants reflect trade-offs between transmissibility and virulence, while original antigenic sin^11^ and convergent immune responses bias immunity toward prior strains, creating vulnerability to newly emerging variants^12,4,13,14^.

Current vaccines, including mRNA vaccine formulations (BNT162b2 and mRNA-1273), adenoviral vector vaccines (Ad26.COV2.S and ChAdOx1) and whole inactivated virus vaccine (CoronaVac, BBIBP-CorV, Covaxin)^15,16^, either exclusively or predominantly target the highly accessible SARS-CoV-2 spike protein. Spike is a viral surface-exposed homotrimer comprising S1 (residues 14–685) and S2 (residues 686–1273) subunits^17^. S1 contains the N-terminal domain (NTD) (14–305) and the receptor-binding domain (RBD) (319–541), while S2 includes the fusion peptide (788–806), proximal fusion region (∼816–833), HR1 (912–984), HR2 (1163–1213), transmembrane domain (1213–1237) and cytoplasmic tail (1237–1273)^18^. The spike is metastable in its prefusion state, and following engagement by human angiotensin-converting enzyme 2 (ACE2) receptor and cleavage by TMPRSS2/Furin, S1 is shed, triggering S2 to fold to an irreversible lower-energy post-fusion six-helix bundle conformation^19,20^, likely driven by helix embedding into the cell membrane^21^. Notably, prefusion-stabilized glycoproteins elicit stronger neutralizing responses than wild-type forms across multiple viral systems^22–26^, motivating proline-stabilization strategies such as 2P (K986P and V987P), widely incorporated in SARS-CoV-2 mRNA and adenoviral vector vaccines^27,28,29^, and hexaproline 6P, (F817P, A892P, A899P, A942P, K986 and V987) extensively used for cryo-EM and screening studies^21^. Antibodies produced in natural infection and vaccination predominantly target the immunodominant RBD^30,31^ and NTD^30,32^. However, as spike has accumulated mutations, many variants have acquired the ability to evade both vaccine-induced and infection-induced immunity. This ongoing dynamical “Red Queen race” between viral antigenic evolution and adaptive immunity undermines conventional vaccine efficacy and necessitates continual strain-specific vaccine updates, similar to seasonal influenza today^33–35^.

An alternative strategy is to develop vaccines that elicit antibodies less prone to viral escape through mutational accumulation. This approach focuses on targeting conserved and functionally essential regions of viral proteins, where mutations are likely to compromise viral fitness. Not all domains of SARS-CoV-2 spike are equally conserved across strains, however. For example, the RBD and NTD domains of Wuhan-Hu-1 (with 614D, 0P, or “ancestral” strain, RefSeq YP_009724390.1, which we refer to here as WT) spike have 50% and 76% sequence identity with SARS-CoV-1, while the S2 subunit has ∼89% identity with SARS-CoV-1, suggesting that S2 may be a promising target for broad protection^36^, particularly if functionally important regions within S2 can be identified. Therapeutics that redirect immune response to such evolutionarily constrained regions should have significantly reduced susceptibility to antigenic drift [mayo]. This is a distinct strategy than previous ones wherein multiple antigenic but mutable regions of spike are presented multivalently, to obtain a broadly reactive polyclonal or monoclonal response^37,38,39^.

Previous attempts to stabilize S2 using proline substitutions or engineered disulfide bonds elicited antibodies capable of engaging diverse coronavirus spike proteins, but with limited neutralization breadth^36,40,41^. Notably, these spike-stabilizing mutations lie within conserved epitopes. So the question remains open as to whether a reductionist strategy of focusing on conserved and functional S2 epitopes, rather than the entire spike or full S2 domain, elicits a more evolutionarily robust neutralizing response.

Generative AI-assisted *de novo* protein design offers a powerful route for immunogen engineering ^42–44^. Although designed immunogens can elicit targeted and broadly neutralizing responses ^45,46^, presenting complex epitopes in their native conformations remains challenging ^47–49^. Building on previous peptide-based ^50^ and scaffold-based approaches against diverse viral pathogens ^45,46,51,52^, we hypothesized that targeted presentation of conserved, antibody-accessible SARS-CoV-2 epitopes in their native prefusion conformation could drive a focused and broadly reactive β-coronavirus immune response. To test this, we grafted two conserved and discontiguous S2 epitope sequences consisting of residues 737-765 and 961-1010 onto *de novo*–designed protein scaffolds, generating AI-Engineered Grafted Immunogen Scaffolds (AEGIS). The two trivalent immunogens elicited epitope-specific antibody responses and neutralized all SARS-CoV-2 variants tested, as well as SARS-CoV-1, and MERS-CoV, in pseudoviruses assays. We further examined how proline-based stabilization within this conserved epitope influences antibody recognition. This work introduces a reductionist vaccine-design strategy that targets discontiguous conformational epitopes using engineered immunogens, offering a portable and broadly neutralizing platform for future pandemic preparedness.

## 2. Results

### 2.1 Residues 737-765 and 961-1010 Form a Strongly Conserved Structured Region That is Transiently Exposed in Molecular Dynamics Spike Trajectories

We conducted multiple sequence alignment (MSA) of 19 human and animal betacoronavirus spike proteins, and identified two conserved regions, residues 737-765 (E1) and 961-1010 (E2), as candidate epitopes for the design of a vaccine immunogen effective for future pandemics **(Fig. 1A)**.This region has been reported earlier as an antibody-targeted site, with studies indicating either complete recognition in 2P variant^53^ or partial recognition^54^. E1 of ancestral Wuhan-Hu-1 strain (WT) has more than 96% identity across 40 SARS-CoV-2 epidemiological lineages, and shares 93% identity with SARS-CoV-1, respectively **(Supplementary Figure 1A)**. It has ∼40% identity with other 5 human-infecting coronaviruses (HCoVs) (**Supplementary Figure 1B)**. E2 of WT is more highly conserved, with more than 95% identity across 40 identified SARS-CoV-2 variants and more than 50% identity with other 5 human-infecting coronaviruses **(Supplementary Figure 1A and 1B)**. The corresponding sequence entropy (*see Methods*), as well as the antibody accessible surface area (AASA) derived from molecular dynamics (MD) trajectories (the glycosylated Folding@home and D. E. Shaw trajectory 10897850) are presented for the full spike (**Fig. 1B and 1C**) and specifically for E1 and E2 (green shaded regions in **Fig. 1B**). Both of these low sequence entropy regions displayed limited AASA; exposure was confined to a small subset of residues (G744-Q755 in E1 and L981-E988 in E2) (green shaded regions in **Fig. 1A)** indicating that these epitopes are buried according to the MD trajectories. Consistent with this, prior computational work from our group indicated that S2 can be antibody-accessible^21^, albeit with significant free energy cost for opening in the absence of external factors. Analysis of the difference in solvent-accessible surface area (ΔSASA) between the open and closed conformations of the SARS-CoV-2 spike protein revealed increased solvent exposure of the conserved S2 epitopes E1 and E2 despite their relatively buried locations in the prefusion spike structure (**Fig. 1D**). Structurally, E1 and E2 comprise predominantly helical segments connected by loops which are partially exposed upon RBD opening, but they require more dramatic conformational opening involving both the RBD and the NTD to be sufficiently exposed to antibodies^21^. Although discontiguous in sequence, the two regions are positioned within 12 Å proximity of one another, forming a coherent structural unit, and suggesting that it is amenable to epitope-focused scaffold design (**Fig. 1E)**.

**Figure 1:**
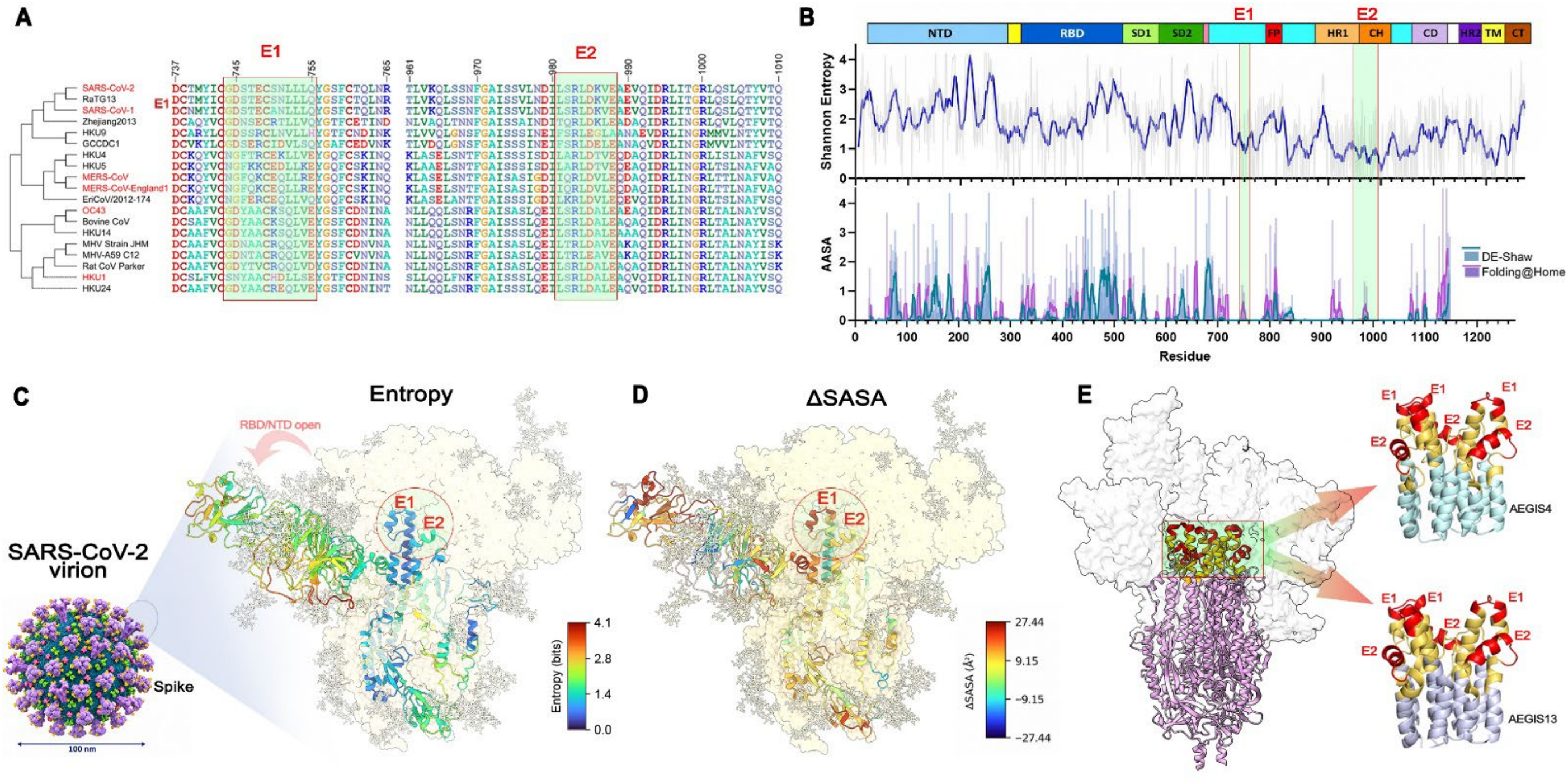
Epitopes E1 and E2 in spike are both conserved and transiently exposed. **(A)** Multiple sequence alignment of β-coronavirus spike proteins across the conserved epitope regions E1 (residues 737–765) and E2 (residues 961–1010). Index numbers refer to those in SARS-CoV-2 spike. The phylogeny on the left follows Gorbalenya et al. and Lau et al.; [91 and 92] dashed branches denote uncertain placements. Conserved residues in E1 and E2 are shown in the green box with red border. Human-infecting viruses are labelled in red. **(B)** Sequence entropy (top) and antibody-accessible surface area (AASA; bottom) for conserved regions identified in panel **(A)** and highlighted across panels **(A–D)**. Domain annotations in **(B)**: NTD, N-terminal domain; RBD, receptor-binding domain; SD1/SD2, subdomains 1 and 2; FP, fusion peptide; HR1/HR2, heptad repeats 1 and 2; CH, central helix; CD, connector domain; TM, transmembrane region; CT, cytoplasmic tail. Conserved residues in E1 and E2 are shown in the green box with a red border. Sequence entropy was smoothed using an 11-residue centered moving average (±5 residues). Antibody-accessible surface area (AASA; probe radius 1 nm) was computed from the D. E. Shaw group trajectory 10897850 and a glycosylated spike trajectory from the Folding@home consortium. AASA values from both trajectories were independently smoothed using a 5-residue centered moving average (±2 residues). **(C)** Smoothed Shannon entropy from **(B)** was mapped onto the simulated RBD open-state spike structure [21] to visualize sequence variability across the protein. Residues were coloured according to their entropy values, ranging from 0 to 4.1 bits, with dark purple indicating highly conserved residues and yellow to reddish-brown indicating progressively greater sequence variability. Glycans are shown as stick representations and E1 and E2 conserved are marked in the red circle in **(C** and **(D)**. **(D)** was smoothed using an 11-residue centered moving average (±5 residues). Changes in solvent-accessible surface area (ΔSASA = SASA_open − SASA_closed) (probe radius 0.14 nm) were mapped onto the open-state spike structure. Residues were coloured according to a continuous scale ranging from −27.44 to +27.44 Å², corresponding approximately to the 95th percentile of absolute ΔSASA values. Values exceeding these limits were saturated at the respective colour-scale endpoints to enhance visualization of regional differences in solvent exposure. **(E)** A full spike trimer is shown with conserved residues within the S2 domain (yellow) highlighted in red. Arrows point to the predicted structures of AEGIS4 and AEGIS13. The rationally identified epitopes (E1 and E2 marked) is shown in red, native scaffold residues in yellow, and the designed scaffold backbone in cyan for AEGIS4 and in purple for AEGIS 13.

Importantly however, these conserved S2 regions have been shown to be accessible by hydrogen-deuterium exchange mass spectrometry ^55^ and cryo-EM studies.^56,57^ We thus selected the whole E1, E2 epitopes to increase the likelihood of preserving native-like conformations upon epitope grafting. We note that, despite the overall conservation of the S2 epitope across β-coronaviruses, mutations have emerged in this region within SARS-CoV-2 lineages and notable examples include S982A in the B.1.1.7 (Alpha) lineage and L981F in the BA.1 (Omicron) lineage. However, these mutations are no longer prevalent in currently circulating variants and are thus of limited relevance today **(Supplementary Figure 1E and F)**.

### 2.2 Selection of designed scaffolds for expression

To present the conserved epitopes in their native prefusion conformation, we extracted the conserved epitopes E1 and E2 from several SARS-CoV-2 spike prefusion structures: PDB 7T9J (Omicron BA.1), PDB 6VSB (Wuhan-Hu-1), or PDB 7XNQ (Omicron BA.4). These sequence/structure pairs were then grafted into single-chain scaffolds using *de novo* designed linkers and termini. Sequence design for the linkers and termini was performed using Rosetta^58^. The role of the designed linkers and termini is to connect the discontiguous epitopes into a single chain and present them in their native prefusion geometry by stabilizing the single-chain construct in a well-folded structure that mimics spike antigenic presentation of this conserved part of the spike protein. Because prefusion spike is 3 chains, epitopes E1 and E2 are generally repeated 3× in a typical designed scaffold. Native disulfide-bonds within E1 (C738–C760 and C743–C749) were generally retained to enhance structural stability. We explored several design strategies that resulted in 28 constructs across five classes that may be categorized by their design strategy. A full description is given in the Methods, but in brief, the strategy was as follows.

We started with one repeat of epitopes E1 and E2 from one of the 3 chains of PDB 6VSB, reverted the non-native prolines to native residues K and V, and connected the two discontiguous epitopes with a 6aa designed linker (**Scaffold 1; Supplementary Figure 2A**). We then introduced the BA.1 mutations N764K, N969K, and L981F to obtain **Scaffold 2 (Supplementary Figure 2B)**. We repeated this process for the Omicron structure PDB 7T9J, and connected E1 and E2 with longer linkers: either 10-residues (**Scaffold 3; Supplementary Figure 2C**), or 16-residues (**Scaffold 4; Supplementary Figure 2D**), both targeted towards a helix-turn-helix structure. **Scaffold 5** took Scaffold 2 and reverted F981L, as in the later BA.4/5 strain. **Scaffold 6** repeated the process of Scaffold 1 but starting from the BA.4 spike sequence and structure PDB 7XNQ. **Scaffolds 7 and 8** extended the linker to a 10 residue *α*-helical linker, while **Scaffolds 9 and 10** used a 16 residue *α*-helical linker. **Scaffold 11 (Supplementary Figure 2E)** took the six discontiguous peptide fragments of E1 and E2 in the Omicron BA.1 spike structure, patched them with 20- or 21-residue linkers, and appended 17 residues to the N-terminus and 16 residues to the C-terminus. All linkers/termini had α-helical preferences. As well, we replaced the native disulfide bond C738-C760 with a non-native disulfide bond in E2 between F970C and G999C to relieve structural strain. Predicted solvent exposure considerations for the termini led us to circularly permute Scaffold 11 to make **Scaffold 12** (**Supplementary Figure 2F**). This circular permutation is retained in all the downstream (higher number) scaffolds. In Scaffolds 12-19, the N- and C-terminal designed regions were 14 and 9 residues respectively. We hypothesized that lengthening the linkers to have more tertiary contacts could increase stability and allow us to reintroduce the native disulfide bond at the N-terminus. This was the strategy for **Scaffolds 13-16 (Supplementary Figure 2G)**, where the linkers are extended to 26 or 28 residues. The N-terminal native disulfide bond was restored and non-native disulfide removed. In addition, we varied the alanine content in these scaffolds from 10% (Scaffold 13), 20% (Scaffold 14), to unrestrained alanine content in Scaffolds 15 and 16 (which had 24% and 21% respectively). Scaffold 16 expressed well and became immunogen **AEGIS13**.

Noting that the structures of the designed scaffolds could be divided into a designed “base” and a native “crown” region (**Supplementary Figure 2H, I**), we extracted the base region, connected it into a single chain using six designed loops, and selected designed sequences that had an an energetic funnel for the base-only domain region. Alanine content was restrained to 20%. Sequences were additionally screened using AlphaFold/RoseTTAFold confidence and *P_near_* values (**Supplementary Table 2**). After patching the native epitopes and redesigning interface and termini residues, the constructs with the highest *RoseTTAFold* GDT scores were designated as **Scaffolds 17–19**. After expression, Scaffold 17 became immunogen **AEGIS4**.

**Scaffolds 20-28** explored several additional features, none of which appeared to improve protein expression. These included redesigned termini to improve the *RoseTTAFold* GDT score, introducing stabilizing proline mutations K986P and V987P within the first of the three instances of epitope E2, removing one instance of epitope E1 from the C-terminus, replacing one instance of epitope E1 with a compact *de novo*–designed helix-turn-helix motif, reintroduction of the above non-native disulfide bonds, and N- and C-terminal helices derived from a leucine-zipper structure (PDB: 4PXJ) (**Supplementary Figure 2J-L**). The constructs were evaluated by incorporating both AlphaFold2 and RoseTTAFold metrics, with screening methods tailored to each class (**Supplementary Table 1**). For example, in the 1-repeat category, confidence scores from AlphaFold and RoseTTAFold were weighted in a 2:1 ratio.

To select sequences using multiple screening criteria with uncertain weights, we applied Stochastic Multi-criteria Acceptability Analysis to the Technique for Order Performance by Similarity to the Ideal Solution (SMAA-TOPSIS), an established method from the field of multiple criteria decision making ^59^. For the initial round of expression, we selected sequences based on their SMAA-TOPSIS ranking, while making sure to select at least one construct from each of the above 5 design strategies (Class I-V) to ensure diversity (**Supplementary Table 1**).

### 2.3 Expression of S2 Scaffolds

His-tagged designs were cloned into pET28a (+) backbones, expressed in SHuffle and BL21(DE3) strains of *E. coli*, and purified by Ni-NTA affinity chromatography. Among the 16 prioritized scaffolds, five constructs were successfully expressed and purified, corresponding to an overall success rate of 31% (**Supplementary Table 1 and Supplementary Figure 3).** Expression success varied by design class: constructs chosen that represented all 3 chains in spike, with 3 repeats of epitopes E1,E2 (Class III), including those that were designed to have explicitly funneled energy landscapes for the designed portion (Class IV), showed 100% successful expression, whereas the single-epitope designs (Class I; one copy of E1/E2) exhibited lower success (22%). No expression was observed for the class of 3-repeat designs with short linkers (Class II), likely reflecting unfavorable linker constraints. Scaffolds 9 and 10 from the single epitope Class I and having a long 16-amino-acid linker expressed, however they displayed pronounced oligomerization, potentially obscuring epitope presentation (**Supplementary Figure 3A**). A similar issue was noted for scaffold 19 from the funneled 3-repeat category, which had a high RoseTTAFold GDT score, but predominantly existed as a dimer, and gradually trimerized upon incubation (**Supplementary figure 3B and 3C**). Given this unfavorable oligomeric arrangement, Scaffold 19 was not pursued for purification.

Among the six constructs that were successfully overexpressed, scaffold 16 from the 3-repeat strategy (hereafter referred to as AEGIS13) and scaffold 17 from the funneled base/3-repeat strategy (hereafter AEGIS4) demonstrated robust expression and purification, making them strong candidates for downstream characterization (**Supplementary Figure 3D and 3E**). Both AEGIS4 and AEGIS13 were purified with Strep-tag affinity chromatography and exhibited a molecular mass of approximately 35 kDa **(Fig. 2B inset)**.

**Figure 2:**
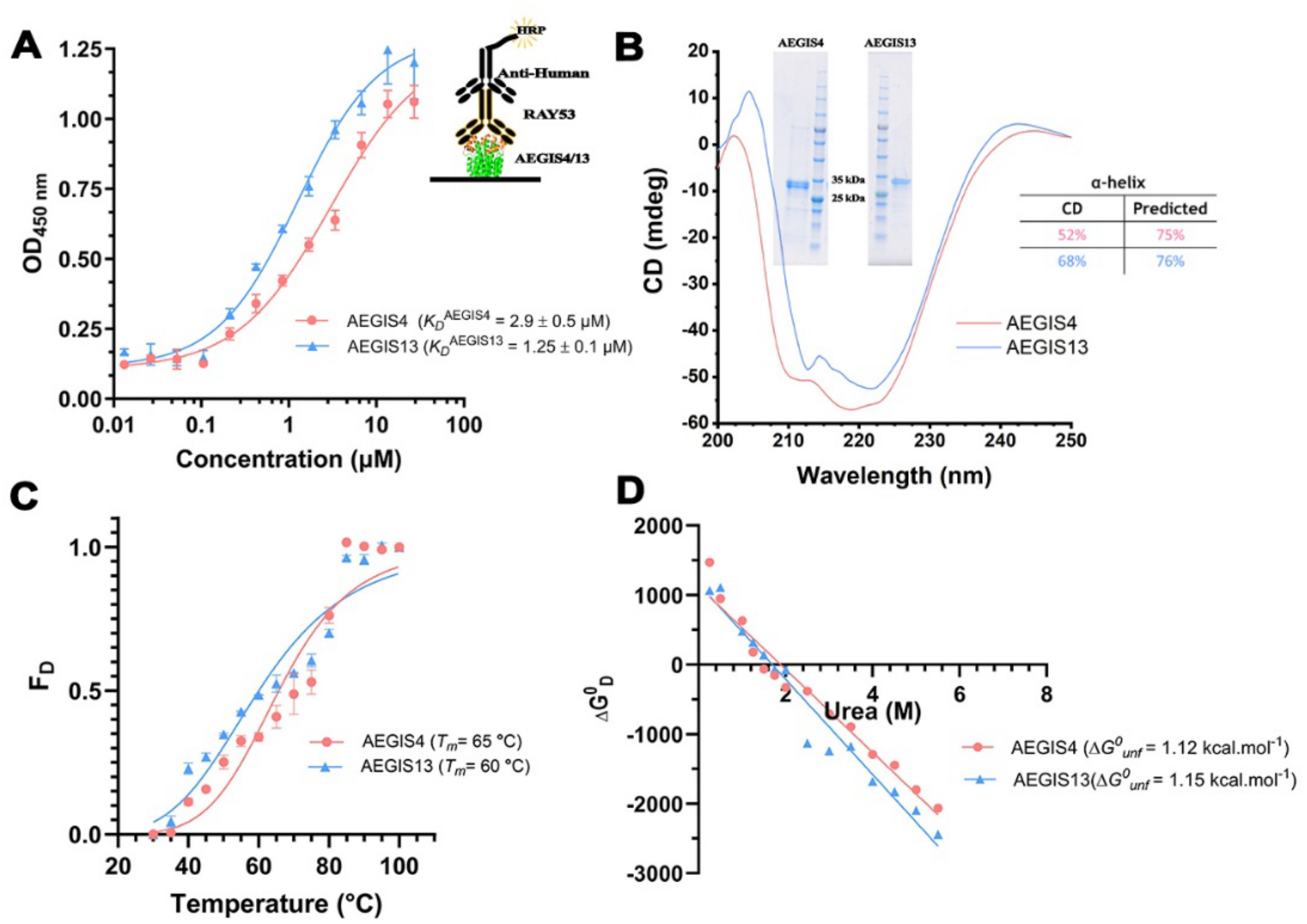
Biophysical characterization of AEGIS4 and AEGIS13. **(A)** Indirect ELISA demonstrating RAY53 binding to AEGIS4 and AEGIS13. As RAY53 recognizes only a portion of E2, the measured K_D_ values were low (1.25–3 µM), but binding confirms that the epitopes remain accessible for immune presentation. **(B)** Circular dichroism spectra of AEGIS4 and AEGIS13 showing 52% and 68% α-helix content by deconvolution, consistent with the computationally predicted ∼75% α-helical structure. Strep-tag affinity–purified proteins at 35 kDa are shown in the inset. **(C)** ANS fluorescence based thermal denaturation profiles of AEGIS4 and AEGIS13 indicating T_m_ values of 70–80 °C. **(D)** Urea denaturation analysis showing tolerance up to 1.5 M urea, with a free energy of unfolding in water (ΔG^0^_unf_) of 1.15 kcal.mol⁻¹; the fraction denatured (FD) is shown in the inset.

**Figure 3:**
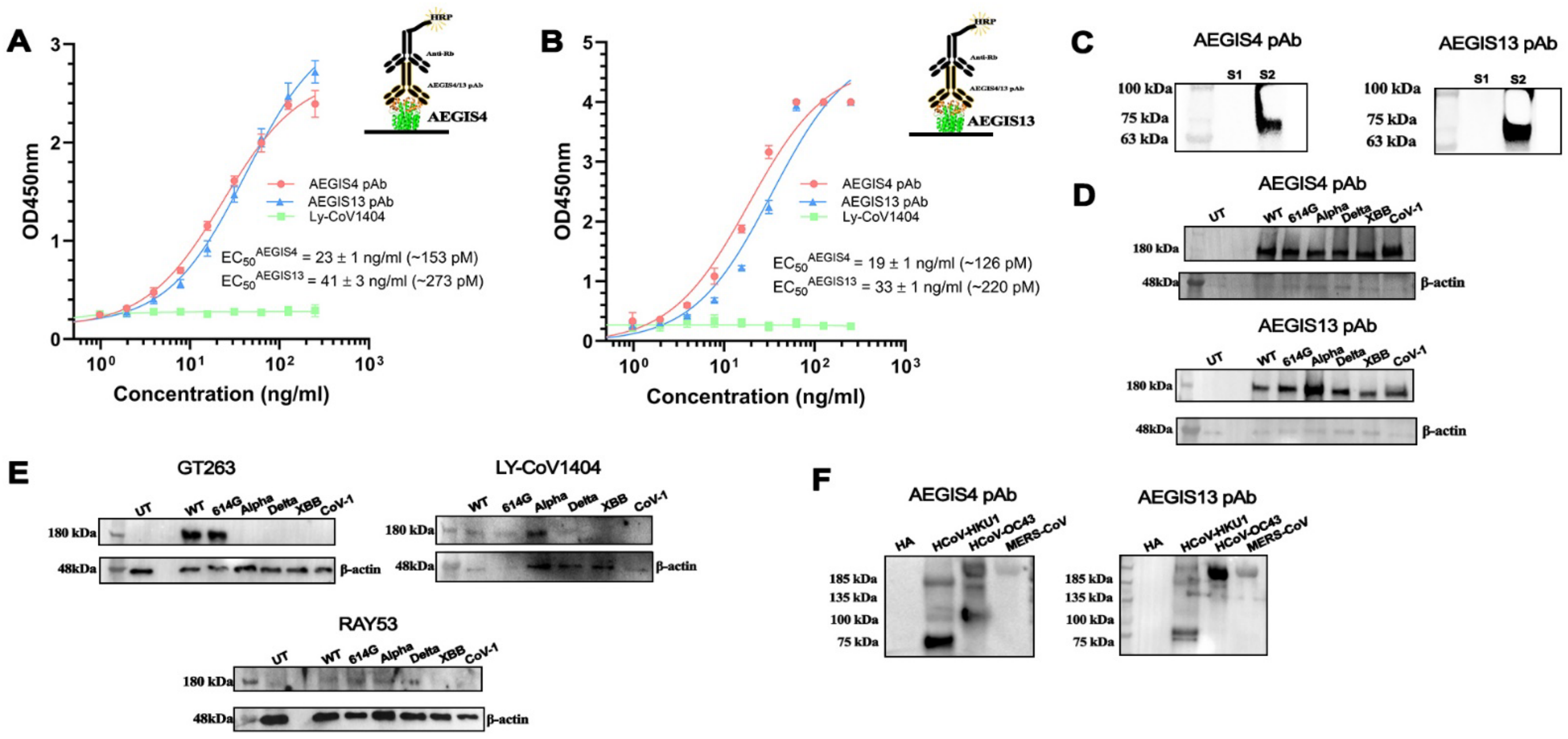
AEGIS4 and AEGIS13 elicit S2-specific polyclonal antibodies with broad cross-reactivity across β-coronaviruses. **(A-B)** Indirect ELISA binding curves of AEGIS4, AEGIS13, and LY-CoV1404 against **(A)** the AEGIS4 immunogen and **(B)** the AEGIS13 immunogen. In both assays, AEGIS4 and AEGIS13 polyclonal antibodies (pAb) showed higher affinity for their cognate immunogens and reduced but significant binding to the non-cognate immunogen, demonstrating scaffold-specific epitope targeting. **(C)** Western blot demonstrating that AEGIS4 and AEGIS13 pAb show no binding to the S1 domain, and selective binding to the S2 domain of the SARS-CoV-2 spike protein. **(D)** Western blot binding of AEGIS4 and AEGIS13 pAb sera to spike proteins from multiple SARS-CoV variants, including Wuhan, D614G, Alpha, Delta, XBB, and SARS-CoV-1. **(E)** Western blot showing loss of binding of GT263, LY-CoV1404, and RAY53 monoclonal antibodies to the same SARS-CoV-2 variant panel and SARS-CoV-1.**(F)** Western blot demonstrating that AEGIS4 and AEGIS13 pAb sera cross-react with HCoV-HKU1, HCoV-OC43, and MERS-CoV spike proteins, while showing no binding to influenza hemagglutinin (negative control).

### 2.4 Purification and characterization of AEGIS4 and AEGIS13

Epitope presentation in the designed constructs was confirmed by binding studies with the RAY53 monoclonal antibody (mAb)^53^. RAY53 recognizes a portion of epitope E2, which however contains a double K986P/V987P mutation. Consistent with this, we observed antibody binding indicating that epitope E2 was accessible, but with modest dissociation constants (*K*_D_) of 2.9 ± 0.5 μM for AEGIS4 and 1.25 ± 0.1 μM for AEGIS13 (**Fig. 2A**).

Secondary structure estimation by circular dichroism (CD) revealed α-helical content of 52% for AEGIS4 and 68% for AEGIS13 (**Fig. 2B**), which are in reasonable agreement but somewhat less than the computationally predicted value of ∼75% α-helical content from the AlphaFold2 folded structures^60^. Thermal denaturation monitored by CD at 222 nm showed that AEGIS4 and AEGIS13 lost 50% of their α-helical CD signal (*T*_m_) at 79 ± 2.5 °C and 70.7 ± 2.8 °C respectively **(Supplementary Figure 4A and 4B**). Despite the presence of partially exposed tryptophan residues in the designed base region (W67, W120 in AEGIS4; W163 in AEGIS13 (**Supplementary Figure 4C**), no intrinsic fluorescence was detected, likely due to solvent quenching. Consequently, we employed an ANS-fluorescence-based thermal denaturation assay, which yielded *T_m_* values of 65 ± 1.2°C for AEGIS4 and 60 ± 1.2 °C for AEGIS13 (**Fig. 2C**), which share the general trend but are slightly less than the melting temperatures as determined by CD. ANS-based urea denaturation studies indicated modest conformational stability compared to typical globular proteins^61^, tolerating hydrophobic exposure up to 1.5 M urea, and extrapolated free energies of unfolding 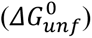 of 1.12 ± 0.1 kcal·mol⁻¹ for AEGIS4 and 1.15 ± 0.11 kcal·mol⁻¹ for AEGIS13 (**Fig. 2D**), corresponding to ≈87% estimated folded populations at 25°C, assuming a two-state model.

**Figure 4:**
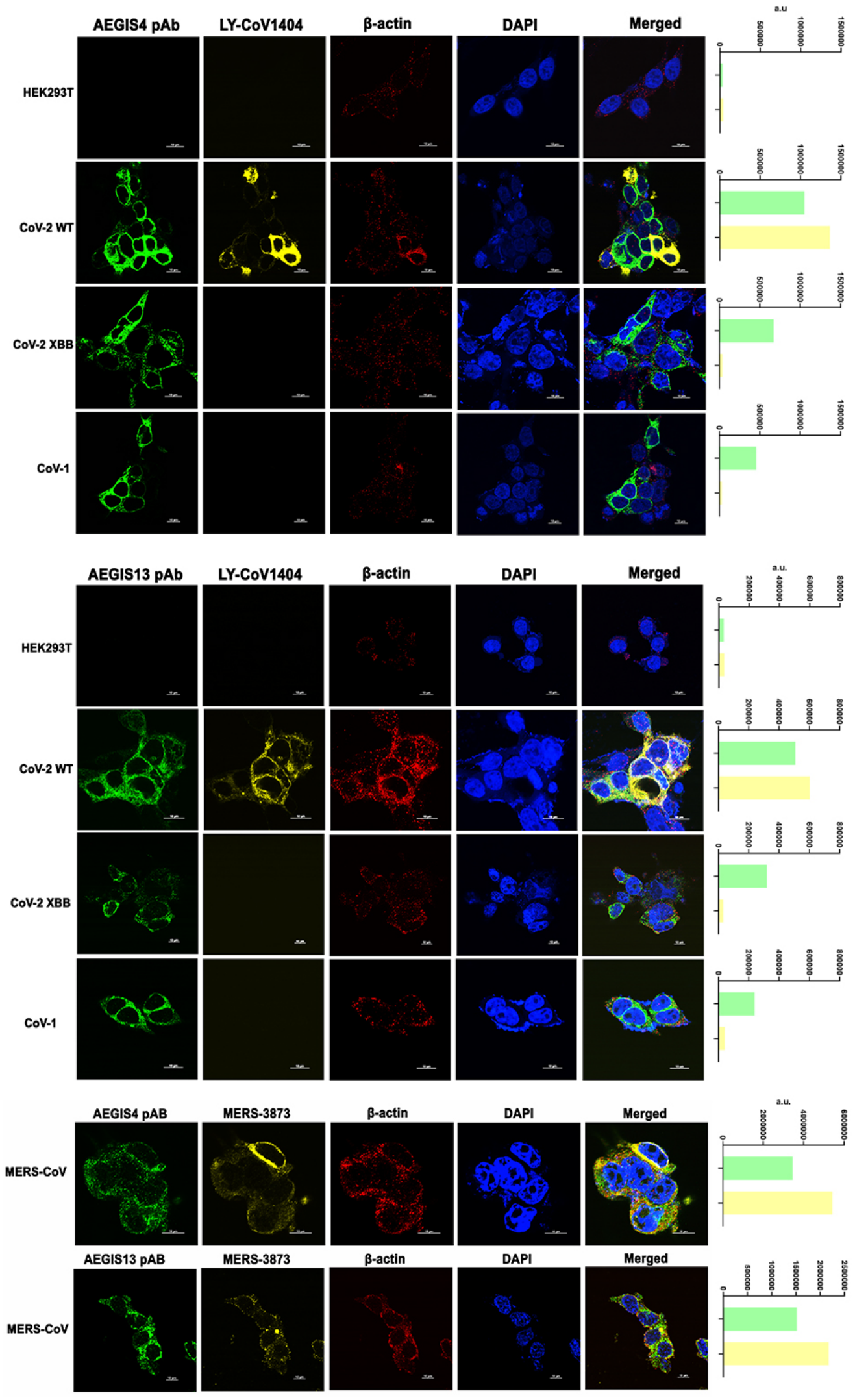
Immunocytochemistry of AEGIS4 and AEGIS13 binding to cell surface-expressed β-coronavirus spike proteins. **(A-B)** HEK293T cells transiently expressing full-length spike proteins from SARS-CoV-2 (WT), XBB, or SARS-CoV-1 were stained with AEGIS4 **(A)** or AEGIS13 **(B)** polyclonal antibodies. LY-CoV1404 was included as a benchmark SARS-CoV-2 antibody. AEGIS4 and AEGIS13 showed robust engagement of WT and XBB CoV-2 spike, as well as that of Cov-1, whereas LY-CoV1404 exhibited no detectable binding to XBB or CoV-1. **(C)** Binding of AEGIS4 and AEGIS13 to cell surface-expressed MERS-CoV spike. MERS-3873, a MERS S1-directed monoclonal antibody, served as a positive control for MERS-CoV spike expression. Untransfected cells confirmed that AEGIS4 and AEGIS13 do not bind non-specifically to endogenous human proteins. The total intensities of the test and control antibodies are shown on the right of each panel and are color-coded to match the corresponding panel colors. All samples were co-stained with β-actin and counterstained with DAPI to visualize nuclei. Scale bars, 10 µm.

### 2.5 AEGIS derived polyclonal antibodies engage β-coronavirus spikes broadly

We sought to validate a focused epitope-specific antibody response to the designed constructs AEGIS4 and AEGIS13 by immunizing New Zealand rabbits with these two immunogens. Antibodies from polyclonal sera (pAbs) were first assessed for reactivity to the conserved epitope rather than the designed scaffold backbone. We leveraged the distinct scaffold sequences in AEGIS4 and AEGIS13 (**Supplementary Table 4**) to distinguish antibodies targeting the grafted E1 or E2 epitopes from those recognizing scaffold-specific regions. ELISA analysis showed that pAbs raised against AEGIS4 bound AEGIS13, and reciprocally that pAbs raised against AEGIS13 bound AEGIS4, indicating that the polyclonal repertoires included antibodies directed against the conserved epitope shared by both scaffolds **(Fig. 3A and Fig. 3B)**. The immunogens share the E1/E2 sequence which is ≈52% of the total length (and thus 48% differing designed scaffold sequence). AEGIS4- and AEGIS13-elicited polyclonal antibodies bound their respective antigens with high affinity, exhibiting half maximal effective concentration (EC_50)_ values ≈20 ng/ml, corresponding to an overall pAb concentration of ≈150 pM (which serves as an upper bound to the dissociation constant). Binding to the non-cognate AEGIS antigen was only slightly reduced, with EC_50_ values ≈30-40 ng/ml (≈250 pM), indicating strong cross-reactivity between polyclonal sera. When tested for binding specificity to SARS-CoV-2 spike subunits, the polyclonal sera showed binding to the S2 subunit, with no detectable binding to S1 (**Fig. 3C**), confirming that the elicited antibodies are directed against epitopes within the S2 region of the spike protein as expected. We further assessed the breadth of reactivity across β-coronavirus strains by testing the pAbs against SARS-CoV-2 Wuhan-Hu-1 strain (WT), variants Alpha, D614G, Delta, and XBB, and SARS-CoV-1. Western blot analysis showed that both AEGIS4 and AEGIS13 pAbs robustly engaged SARS-CoV-2 WT and all tested variants, and notably, also recognized SARS-CoV-1 **(Fig. 3D)**. Furthermore, the pAbs exhibited no cross-reactivity with HEK293T cell lysates, indicating minimal non-specific binding to human proteins. Comparative analysis was performed using several benchmark antibodies: RBD-targeting LY-CoV1404 (bebtelovimab), stem-targeting GT263, and S2-targeting RAY53. While LY-CoV1404, GT263, and RAY53 began to lose binding to CoV-2 spike for Delta, Alpha, and Delta variants, respectively (and later variants), AEGIS4/13 pAbs maintained consistent binding across all tested SARS-CoV-2 variants **(Fig. 3D, E)**. To test the limits of the breadth of reactivity, we probed AEGIS4/13 pAbs against spike proteins from more distant human coronaviruses HCoV-HKU1, HCoV-OC43, and MERS-CoV. The pAbs, at half the dilution, successfully engaged all three β-coronavirus spikes, but did not bind influenza A H1N1 hemagglutinin, underscoring their specificity for conserved β-coronavirus S2 domains (**Fig. 3F, Supplementary Figure 5A and 5B**). Interestingly, LY-CoV1404 exhibited high binding affinity to HCoV-OC43 (*K_D_*≈71pM), and Western blot analysis of non-denatured and denatured spike proteins further confirmed that LY-CoV1404 recognizes conformational epitopes in MERS-CoV, HCoV-HKU1 and HCoV-OC43 (**Supplementary Figure 5C**).

**Figure 5:**
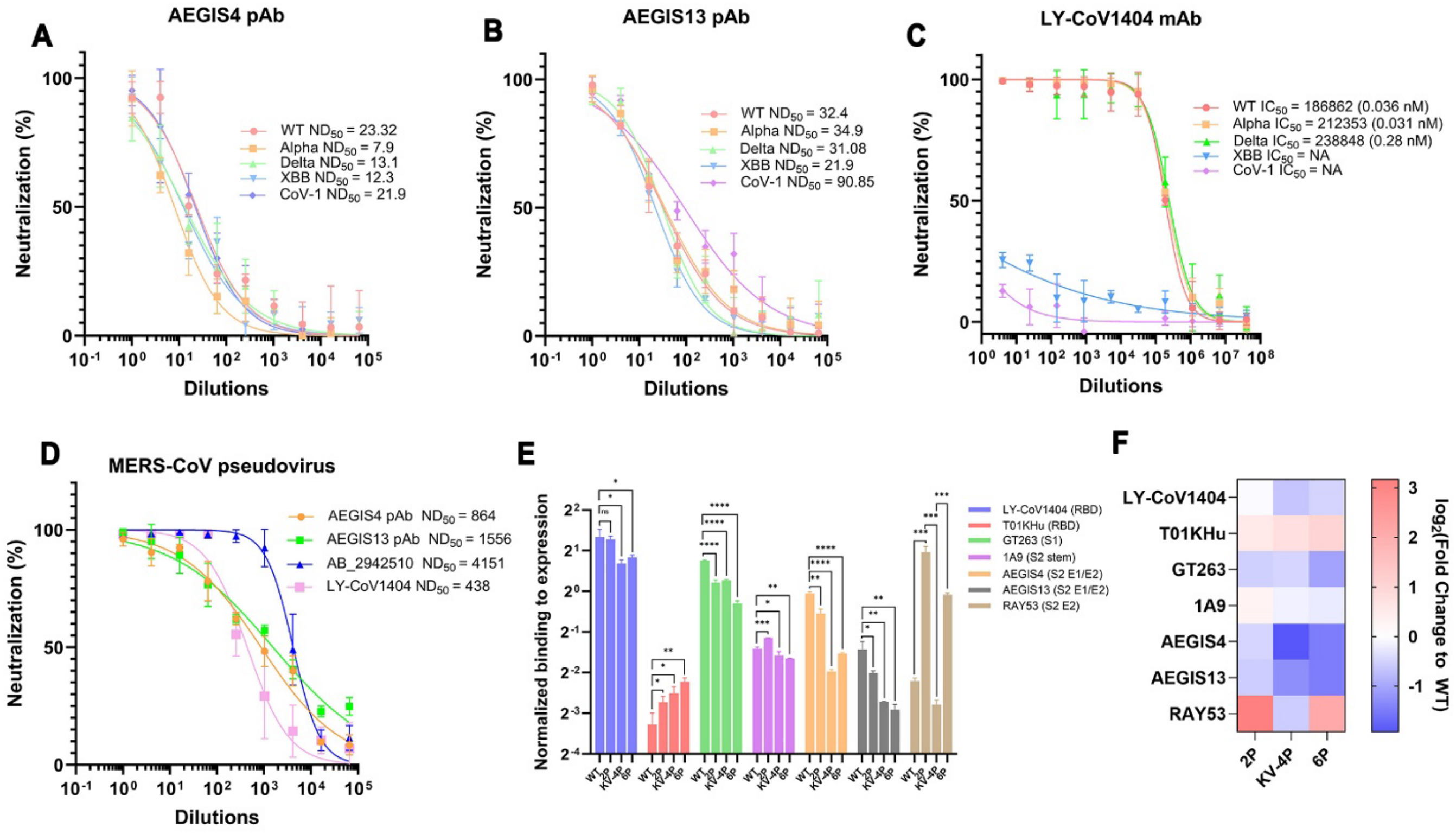
Pseudovirus neutralization breadth of AEGIS antibodies. Neutralization activity of AEGIS4-generated pAbs **(A)**, AEGIS13-generated pAbs **(B)**, and LY-CoV1404 **(C)** against pseudoviruses bearing spike proteins from SARS-CoV-2 WT, Alpha, Delta, XBB, and SARS-CoV-1. Dose response curves were generated from serial antibody dilutions, and 50% neutralization titres (ND₅₀) were determined by nonlinear regression. **(D)** Neutralization of MERS-CoV pseudovirus by AEGIS4-derived pAbs, AEGIS13-derived pAbs,LY-COV1404 and a MERS-S1 targeting monoclonal antibody (AB_2942510). **(E)** Binding of seven spike-targeting monoclonal antibodies (mAbs) and AEGIS -derived polyclonal antibodies (pAbs) to WT, 2P, and 6P and KV-4P SARS-CoV-2 spike proteins. Geometric mean of fluorescence intensity (GMFI) of antibody binding was normalized to spike expression (GMFI). Antibodies LY-CoV1404, GT263, T01KHu, AEGIS4, and AEGIS13 showed reduced binding to the proline-stabilized spike mutants (2P and 6P) compared with WT. RAY53 showed increased binding to 2P and 6P. One way ANOVA was performed with a 95% confidence level. Statistical significance is indicated as: ****p < 0.0001, ***p < 0.001, **p < 0.01, *p<0.05 and ns for p > 0.05. **(F)** Heatmap showing the log_2_ fold change in normalized binding of antibodies to proline-stabilized spike mutants relative to wild-type (WT) spike. All data represent mean ± s.d., n = 3 independent experiments. ND50 = 50% neutralization dilution.

Although western blots show that AEGIS pAbs can bind to denatured spike proteins of β-coronaviruses, their ability to recognize conserved S2 epitopes may be hindered in native spike conformations. Immunocytochemistry (ICC) assays testing binding to cell surface–displayed, SARS-CoV-2 spike proteins demonstrated that AEGIS4 and AEGIS13 pAbs effectively engaged presumptively folded spike protein across strains in all tested variants of SARS-CoV-2, as well as SARS-CoV-1 **(Fig. 4AA, Band Supplementary figure 5D and 5E)**, consistent with western blot findings. In contrast, LY-CoV1404 failed to bind spike proteins of the XBB variant or SARS-CoV-1. Furthermore, AEGIS4 and AEGIS13 pAbs also recognized the MERS-CoV spike protein, corroborating their western blot reactivity **(Fig. 4C)**. These results indicate that immunization with AEGIS4/13 not only elicits broadly reactive antibodies against β-coronaviruses but also enables recognition of the conserved S2 region in native-like prefusion conformations when expressed on the cell membrane.

### 2.6 AEGIS4/13 pAb neutralizes multiple β-coronaviruses

Previous studies have demonstrated that antibodies raised against the S2 domain of the SARS-CoV-2 spike protein can bind to spike, but fail to neutralize the virus^62,63,62,64^. However, Hsieh et al.^41^ showed that when the S2 domain of SARS-CoV-2 is disulfide- and proline-stabilized, it *can* elicit broadly neutralizing antibodies against SARS-CoV-2, SARS-CoV-1, and MERS-CoV. These findings underscore the importance of maintaining the correct native conformation of the S2 domain in order to generate effective antibodies.

Other previous studies have also shown that entry-inhibition and neutralization of SARS-CoV-2 spike pseudotyped viruses shows a strong correlation with authentic SARS-CoV-2 virus (r = 0.87–0.93) ^65,66^. We thus evaluated the neutralization efficiency of AEGIS pAbs against lentiviruses pseudotyped with SARS-CoV-2 spike variants as well as with SARS-CoV-1 spike. AEGIS4- and AEGIS13-derived pAbs exhibited consistent neutralization across all tested SARS-CoV-2 variants, with 50% neutralization dilution (ND_50_) values ranging from ≈8✕ to ≈35✕, **(Fig. 5A and 5B)**. Notably, although the immunogens AEGIS4 and AEGIS13 have the epitope sequence corresponding to that of BA.1 spike, which contains N969K and L981F mutations (**Supplementary Figure 6A**), the resulting pAbs still effectively neutralized all variants tested. The N969K mutation is also present in the XBB variant and in currently circulating strains such as JN.1, PQ.16.1.1, NB.1.8.1, XFG and BA.3.2 (as of 3^rd^ September 2026). These results suggest that even with point mutations in highly conserved regions, and even though the conserved regions themselves are shielded from solvent in cryo-EM structures, the polyclonal response is sufficiently diverse and effective in binding to retain neutralizing efficacy.

On the other hand, previous results involving polyclonal antibodies raised against the whole spike^67^ or RBD^67,68,63^ of SARS-CoV-2 WT failed to show neutralization against later omicron variants. Similarly, the mAb LY-CoV1404 exhibited significantly higher potency than AEGIS pAbs against WT, Alpha, and Delta variants, but lost neutralization efficacy for the XBB variant, consistent with the above immunocytochemistry and western blot results, as well as the above-mentioned previous reports^69^ describing polyclonal antigenic escape **(Fig. 5C)**. Importantly, both AEGIS4 and AEGIS13 pAbs also neutralized lentiviruses pseudotyped with SARS-CoV-1 spike, with ND_50_ values comparable to WT SARS-CoV-2, whereas LY-CoV1404 failed to neutralize SARS-CoV-1 **(Fig. 5A, B,C)**. When tested against MERS-CoV, AEGIS4 and AEGIS13 showed surprisingly strong neutralization, with dilution ND_50_ values of 864✕ and 1556✕ respectively **(Fig. 5D)**. A positive control monoclonal antibody AB_2942510, which targets the S1 domain of MERS-CoV, had a dilution ND_50_ of 4151✕ (∼160 pM) **(Fig. 5D)**. Perhaps surprisingly in light of its inefficacy against XBB and CoV-1, LY-CoV1404 showed an ND_50_ of 438✕ (∼15.2 nM) against MERS-CoV, a more evolutionarily distant virus. These results suggest that antibodies elicited by designed immunogens focusing response to conserved S2 epitopes in spike can exhibit broad and effective neutralization across SARS-CoV-2 variants, SARS-CoV-1, and MERS-CoV, highlighting the potential of conformationally preserved S2 epitopes for pan-β-coronavirus vaccine design.

The relatively shallow neutralization slopes observed for AEGIS pAbs, compared to monoclonal antibodies, suggest a heterogeneous antibody population with diverse binding affinities and neutralization efficacies to the S2 epitopes on spike protein. Even with immune focusing, the diversity in Ab affinity in a polyclonal may still broaden the neutralization curve relative to a mAb, as observable by the shallower slopes of the polyclonal neutralization curves in **Fig. 5A-D**. Each mAb neutralization curve obeys a Hill function 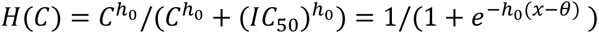, where *C* is the concentration, ℎ_0_ is the Hill coefficient, *x* =*ln C* and *θ* =*ln* (*IC*_50_). The smooth neutralization curve of the polyclonal itself in the form of a Hill function, as opposed to a series of distinct rises, implies that a large number of mAbs with diverse *IC*_50_ values and contribute in small quantities to the neutralization, i.e. the polyclonal neutralization curve may be written as 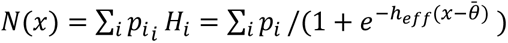 with ∑*_i_p_i_* = 1, where the effective Hill function ℎ*_eff_* for the mixture is related to the Hill coefficients of the mAb components by 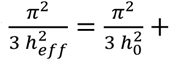 *Var_p_*(*IC*_50_) + *Var_p_*(*ln f*), where *Var_p_*(*IC*_50_) is the variance in the *IC*_50_ values, and *Var_p_*(*ln f*) is the variance in the log fractions of each mAb species present in the polyclonal (∑*_i_ f_i_* = 1) (see Methods and **Supplementary data 1**). As a first approximation, we can read off the values of ℎ_0_ and ℎ*_eff_* from the plots in **Fig. 5** and relate the *IC*_50_ values to an effective neutralization/binding free energy, to obtain an estimate for the variance in binding neutralization free energies 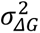 of the monoclonal species contained in the polyclonal. This gives a range of neutralization free energies *σ_ΔG_* ≈ 1.0–1.1 kcal/mol for AEGIS4 (1.1–1.2 kcal/mol for AEGIS13) against SARS-CoV-2 variants, and *σ_ΔG_* ≈1.7–1.9 kcal/mol for AEGIS4 (2.4–2.6 kcal/mol for AEGIS13) against MERS. A relatively modest dispersion in neutralizing/binding free energy can thus result in significant broadening of the neutralization curve for a polyclonal mixture.

### 2.7 Proline mutations alter conserved epitope accessibility

Spike proteins of SARS-CoV-2 and MERS-CoV have been refractory to structural determination due to the insolubility of WT spike protein related to loss of prefusion folded structure. To mitigate this problem in SARS-CoV-2 spike, 6 proline mutations stabilizing the spike protein in the prefusion conformation were introduced (K986P, V987P and F817P, A892P, A899P, A942P, hereafter “6P spike”)^70^. Two of these proline substitutions (K986P, V987P) happen to lie in the conserved E2 epitope. We thus hypothesized that the proline substitutions in “2P spike” (K986P, V987P) and 6P spike may have introduced sequence- and/or structural alterations that would reduce the binding and therefore immunological generation of potential broadly neutralizing antibodies in prefusion-stabilized spike vaccine-induced immunity. To test this hypothesis, we designed 2P, 6P, and “KV-4P” (F817P, A892P, A899P, A942P) spike variants through site-directed mutagenesis, and quantified both the expression of the spike variant and the binding of various antibodies, including antibodies to the RBD, stem, and conserved S2 epitopes.

Consistent with this hypothesis, both AEGIS4 and AEGIS13 polyclonal antibodies showed a ∼1.4-fold *reduction* in expression-normalized binding to 2P spike from WT spike, and a ∼2.8-fold decrease to 6P spike relative to WT, supporting the view that proline substitutions introduce both direct sequence masking and indirect (allosteric) structural masking of conserved epitopes **(Fig. 5E, F and Supplementary Fig. 6B, D,G)**. Including only structural masking proline mutations outside of the epitope in KV-4P did not restore binding of AEGIS pAbs to WT values; instead, expression-normalized binding was either weaker than 6P (AEGIS4) or modestly increased from 6P (AEGIS13), indicating that these 4 spike-stabilizing proline mutations allosterically inhibit access to the S2 hinge apex. Proline mutations also modulated the affinity of RBD and stem binding antibodies, implying that proline mutations in the S2 region introduce conformational changes in other domains of spike, including the RBD and stem regions. LY-CoV1404 exhibited negligible reduction from WT in binding the 2P mutant, but a 1.4-fold decrease relative to WT for the 6P mutant, and similarly for KV-4P. Another RBD-binding Ab, T01KHu, showed a systematic trend of increase in binding as prolines were added. Previous structural studies have shown that proline-mediated stabilization of the pre-fusion state shifts equilibrium towards RBD-down states, so the above trend suggests T01KHu prefers to bind to the RBD-down configuration, while LY-CoV1404, prefers to bind to the RBD-up configuration. The proline induced effects were not limited to RBD and were observed to have a similar effect for exposed S1 domain-binding antibodies. GT263 mAb, which targets an exposed region within the S1 domain, exhibited a systematic reduction in binding with proline addition. On the other hand, for the stem-targeting mAb 1A9, which targets the S2 domain at aa 1029-1192, there is essentially no effect of proline mutations on binding– the binding signal is predominantly due to effects on expression and binding per expression is roughly constant (Supplementary Fig. 6G). These results suggest that proline mutations in the S2 region can inhibit binding to the E1 and E2 epitopes, as well as inducing allosteric conformational changes that affect the binding of the RBD and S1 regions.

Comparing the reductions in binding per expression of 2P spike and that of KV-4P spike allows us to distinguish the relative contributions of binding of AEGIS polyclonals due to direct mutation of the E2 epitope sequence, as well as the indirect allosteric “structural masking” of the epitope by mutations outside of the epitope in spike **(Supplemental Table 5)**. Taking the difference in the logs of these two reductions from WT in **Fig. 5E**, structural masking to direct epitope, amounts to taking the differences in the binding energies for 2P and KV-4P: (ln(WT)−ln(KV4P)) − (ln(WT)−ln(2P))=(*ε*(2P)−*ε*(KV4P))/*kT*. The values, given in **Supplemental Table 5**, indicate that for the AEGIS polyclonals, structural masking (albeit by 4 substitutions) is more important than epitope sequence mutation (by two substitutions). This is in part due to the dependence of the accessibility to the cryptic epitope on structural plasticity, which is reduced by proline mutations, and also in part due to the fact that the AEGIS antibodies are a polyclonal distribution engaging multiple subsequences within the E1 and E2 epitopes that can thus retain some binding after epitope mutation. For the RBD-engaging LY-CoV1404, the structural masking of KV-4P also exceeds that of 2P (**Supplementary Figure 6H**). For (stem binding) GT263 the effects are comparable, while for (RBD-binding) T01KHu, the proline substitutions in KV-4P favor binding slightly more than the substitutions in 2P. Aside from RAY53 and the AEGIS Abs, all proline mutations are remote from these mAb epitopes; e.g. the distance from the epitope of 1A9 to the proline substitutions ranges from 21Å to over 90Å.

To further test the relative roles of direct sequence effects vs. allosteric structural masking of the S2 epitope, we analyzed the binding of RAY53– a monoclonal antibody whose putative epitope in the S2 region of MERS spike overlaps with E2 in SARS-CoV-2 spike and includes the mutations K986P and V987P. As expected then for RAY53, the strongest binding was to the 2P mutant of SARS-CoV-2 spike (**Fig. 5E, F, Supplementary Fig. 6G and 6I)**. WT spike then plays the role of a “direct mutation” to the sequence of the epitope, while the 6P mutant, containing the putative epitope sequence as well as non-local proline substitutions, plays the role of an allosteric structural masking variant, as was observed for the AEGIS Abs. Unlike the pAb sera raised to E1/E2, RAY53 mAb does not have the flexibility of shifting population to other locations along the S2 epitope, and the effects of direct mutation are correspondingly more severe than structural masking: WT and 6P exhibit a 9-fold reduction and 2-fold reduction from 2P respectively. The KV-4P mutant plays the role of combined direct epitope mutation and indirect allosteric masking and thus had the weakest binding of the strains tested, with a nearly 14-fold reduction. Binding to additional proline variants is shown in **Supplementary Figure 6C, D, G, and I.**

The measured *K_d_* ≈ 100 *nM* of RAY53 to WT spike on expi293 cells can be used as a benchmark to predict *K_d_* values for the other proline variants (Supplementary Data 2 Section and Supplementary Fig. 6I). These predicted values are in line with measured 3A3 binding to hexapro spike, and to EC50 values of RAY53 against KV-4P and predict the strongest binding for the 2P and 3P constructs. The measured *K_d_* = 74.5 *pM* for LY-CoV1404 to hexapro (6P) spike suggests that, under the conditions of the experiment in Fig. 5E, available binding epitopes on spike are essentially fully occupied by antibodies. Reductions of binding between variants then measure the effective number of available epitopes *ν_ep_*, which shows a decreasing trend as prolines are added (Supplementary Data 2 Section and Supplementary Fig. 6H).

The proline mutations in the 6P mutant are the combination of those in the 2P + KV-4P mutants. This allows us to investigate epistasis effects on the addition of those prolines. In the absence of epistasis or cooperativity, the effects of the 2P and KV-4P mutations on binding free energy (or log of the normalized signal intensity) would be purely additive. If the combined effects of proline mutation are larger for 6P than those of the sum of 2P and KV-4P, then there is positive cooperativity or positive epistasis. Conversely, if the combined effects are less than the sum of the individual effects, then there is negative cooperativity or negative epistasis. The values given in **Supplementary Table 5** indicate negative cooperativity (negative epistasis) for all antibodies except GT263, which binds a proprietary epitope in the center S1 region of spike; for this antibody, the effects of proline-induced reduction in binding are purely additive. For S2 binding antibodies AEGIS4/13 and especially RAY53, the effects of prolines show significant negative cooperativity (negative epistasis). The RBD binding antibodies LY-CoV1404 and T01KHu both show moderate negative cooperativity due to the proline mutations, though for LY-CoV1404 they reduce binding while for T01KHu they increase binding. These results suggest that the largest reductions in binding of antibodies to the S2 epitope will be observed early in viral evolution from present day strains; if an antibody remains effective after these initial mutations, subsequent mutations may be less capable of inducing antigenic escape. In this context, the biggest concern for the robustness of a broadly neutralizing antibody therapeutic targeting a conserved epitope is the potential for “allosteric antigenic escape” by mutations outside of the functionally important region of the spike protein.

## Discussion

Historic pandemics, such as the 2019 COVID pandemic or the 1918 influenza pandemic, have been pivotal events with profound global consequences. Therapeutic strategies to prepare for such a future pandemic has thus become a priority for both national and international health organizations. In this context for *β*-coronaviruses, the surface of viral spike protein functions as a kind of white-elephant gift, diverting immune response to immunodominant but non-conserved regions of the virus instead of conserved sites that could enable broad host protection across strains. On the other hand, durable, cross-variant protection may potentially be induced by “immunological focusing”, directed towards conserved, functionally constrained regions that natural selection cannot readily alter without risk of fitness loss^37,39^. Such a strategy could potentially provide short circuits to an ongoing game of evolutionary dynamics wherein therapeutics that are effective for a given viral variant can essentially induce their own obsolescence by selecting strongly on strain-specific antigenic features, limiting their capture radius of effectiveness and allowing antigenic escape by highly mutable regions. This raises a central question as to whether a vaccine strategy that selectively focuses natural immunity towards conserved and functionally critical regions could elicit broad protection across diverse coronavirus variants, present and future.

To address this question, we demonstrated that *de novo* designed immunogens displaying conserved viral epitopes can redirect and focus immunological response, offering an alternative reductionist strategy for broad coronavirus protection. We identified two transiently accessible, cryptic epitopes at the apex of the S2 domain of SARS-CoV-2 that are highly conserved across diverse variants, as well as other β-coronaviruses. The epitopes display remarkable long-term evolutionary stability, yet also show at least transient exposure, implying they are not completely sequestered from the immune system. That said, the abundance of highly immunogenic targets on the RBD and NTD of spike presents significant target distraction to the immune system, so that antibodies to these latter regions dominate (and may saturate) the immune response. An AI-Engineered Grafted Immunogen Scaffold (AEGIS) design strategy established that discontiguous but spatially proximal conserved epitopes can be made to retain their native conformation outside the context of full spike, overcoming the intrinsic instability typically seen in isolated S2 domains. As well, presenting two conserved epitopes in the immunogen scaffold provides some fault tolerance, through an induced polyclonal cohort of antibodies resilient to strains with a single point mutation in one or the other conserved epitope. For example, although AEGIS4/13 displayed BA.1-associated mutations from Wuhan strain (N764K, N969K, and L981F), the resulting pAbs still retained broad binding to and neutralization of other strains without those mutations, underscoring the advantages of a polyclonal antibody response, as well as the advantages of presenting more than one discontiguous but spatially proximal conserved epitope.

The ability of trimer-mimetic three-repeat scaffolds to raise antibodies that could neutralize pseudovirus– which antibodies raised directly against S2 domain^71^ have been unable to do– underscores the importance of native conformational presentation of the conserved S2 epitopes. Conformational presentation was accomplished for AEGIS immunogens by scaffolding the epitopes with a *de novo* designed structural “base” that presents the epitopes as a “crown”. Previous studies have shown that while most S2-targeting antibodies are broadly reactive across strains of SARS-CoV-2^76^, the majority are non-neutralizing, and instead confer protection primarily through antibody-dependent cellular cytotoxicity^77,78,32,79,80,81^. In contrast, several neutralizing antibodies to RSV, HIV, and SARS-CoV-2 that are conformationally selective^53,72,73,74,75^. The neutralization breadth in our work showcases the intriguing potential of conformationally stabilized S2 epitopes to drive potent, infection-blocking antibody responses focused on key ‘weak spots’ within the virus.

In using the LY-CoV1404 mAb as a negative control, we found that LY-CoV1404 lost binding and neutralization efficacy to omicron XBB.1 in our assays, as well as SARS-CoV-1, consistent with its known loss of therapeutic efficacy in treating emerging omicron strain SARS-CoV-2 variants. The serendipitous discovery that LY-CoV1404 bound HCoV-OC43 and neutralized MERS-CoV—both phylogenetically more distant than the above viruses—supports the potential of strategies to repurpose discontinued/obsolete antibodies to target other human viruses. Some precedent that epitope-level breadth need not follow phylogenetic distance for a given antibody, so that the efficacy coverage was phylogenetically “patchy”, has been seen in *β*-coronaviruses^82^.

The 2P and 6P proline substitutions described here were originally introduced to stabilize the intrinsically dynamic SARS-CoV-2 spike in the prefusion state, enabling its purification in soluble form and facilitating high-resolution structural analysis^28,70^. However, our findings revealed a masking effect due to the incorporation of prolines in spike, in which stabilizing proline mutations, while invaluable for structural studies, alter the conserved S2 epitope sequence so as to reduce antibody binding to conserved S2 epitopes, and also alter native spike conformational dynamics so as to hinder accessibility to those conserved S2 epitopes.

It is a reasonable assumption then that one result of proline mutations is to restrict the breadth of current mRNA vaccines by suppressing S2-directed broadly neutralizing antibodies. Consistent with this assumption, a prior attempt to identify broadly neutralizing antibodies by immunizing mice with mutated, disulfide-stabilized MERS S2 domain^22^ also bearing V1060P and L1061P mutations (corresponding to K986P and V987P in 2P and 6P SARS-CoV2 spike) were able to engage proline-mutated SARS-CoV-2 spike, but failed to neutralize pseudotyped viruses with non-proline-mutated ancestral spike and Omicron BA.1 spike^53^. In a separate study, Dacon et al.^83^ also reported that binding of fusion-peptide–directed antibodies was reduced to S2 constructs containing either the 2P or 6P prefusion-stabilizing mutations. The inhibition of fusion peptide-directed antibodies by 6P (which contains F817P within the fusion peptide) and 2P in their study is analogous to direct inhibition by 2P and allosteric inhibition by KV-4P observed in our study. These results raise the concern that incorporation of engineered prolines^27,28^, which are widely used in current mRNA and adenoviral vector vaccines^84–86^, may impose sequence- and structure-dependent impediments to conserved epitope presentation, thus inhibiting the generation of the corresponding broadly neutralizing antibodies. Reversion of the two epitope-proximal prolines in KV-4P to their native residues did not completely restore WT-level binding, indicating that both sequence and allosteric structural perturbations can still reduce binding to the conserved S2 epitope. Direct and allosteric proline effects may have also hindered the identification of S2-directed (and potentially other) broadly neutralizing antibodies in assays where prefusion-stabilized spike is used as bait. These findings point to the need for native S2-preserving immunogens and suggest that, in spite of the fact that proline-stabilized spikes are a nearly ubiquitous strategy^29^, their inclusion appears to come at a cost—namely that of losing broader potency due to the alteration of one of the most highly conserved accessible epitopes.

There is also a potential concern due to allosteric masking of the S2 domain, that even if the S2 apex epitope region remains conserved, non-local mutations could allosterically inhibit the binding of conserved S2 epitope-directed antibodies, providing an alternate mechanism for antigenic escape. The inhibition of opening and closing dynamics that expose the S2 apex also comes at the cost of engaging the ACE2 receptor by presumably inhibiting the RBD up state and thus may have functional penalties associated with it as well. A study of this interplay is an interesting topic for future analysis.

Another future direction that could be fruitful for both studies of viral evolution and therapeutic applications would be the isolation and structural and functional characterization of a monoclonal antibody arising from an AEGIS-immunized animal. AEGIS scaffolds presenting the conserved E1 and E2 epitopes also have the potential utility to “fish” for conserved epitope-binding antibodies from a vast and diverse pool of convalescent patient sera.

Together, these findings demonstrate that conserved epitopes in the apex of the S2 domain of viral spike protein, typically overlooked by strategies targeting immunodominant and rapidly evolving spike domains, contains latent vulnerabilities that can be exploited through *de novo* designed synthetic immunogens maintaining the epitope’s native structural presentation. By showing that epitope-focused S2 immunogens can elicit broad, cross-lineage neutralizing antibodies, while revealing how proline-based pre-fusion stabilization can mask these conserved epitopes, this work expands on the possible immunologic strategies in rational coronavirus vaccine design. AEGIS scaffolds could establish a template for next-generation pan-coronavirus vaccine immunogens that focus immunity on regions that the virus could find difficult to change without significant fitness penalty. This platform provides a generalizable and portable framework for structurally guided epitope grafting to induce immunological focusing, which may be capable of overcoming longstanding barriers to broad neutralizing immunity.

## Acknowledgement

This study was supported by the Canadian Institutes of Health Research (CIHR) through a Project Grant [PJT 206213] and three Project Grant Priority Announcement awards under Pandemic Preparedness and Health Emergencies Research [PPE 185815 and PPE 204171] and Research on Prevention or Response to COVID-19 or Similar Future Pandemics [PRP 192231]. Funding for PRP 192231 was provided by the McDonald Ventilator Research Fund in partnership with Queen’s University. This work was also supported by Mitacs through the Mitacs Accelerate Program [Application Refs. IT18962 (P.G. and S.C.C.H.) and IT33717 (S.S.)], in partnership with ProMIS Neurosciences Inc., and by Canada’s Digital Technology Supercluster (CDTS), in partnership with Dr. Steven Slater and Naussler Biosciences. Computational resources and services were provided by Compute Canada [RRG 3071] and Advanced Research Computing at the University of British Columbia. S.S. also received support through a Research Trainee fellowship from Michael Smith Health Research BC. The graphical abstract was created with BioRender.com.

## Author contributions

S.S.P. conceived and supervised the project. P.G. identified conserved epitopes in spike protein. S.C.C.H. computationally designed immunogens. S.C.C.H., P.G. and S.S.P. analyzed computational data. S.S., S.S.P. and N.T. designed experiments and analyzed experimental data. S.S. and P.S. performed experiments. S.S.P. developed theoretical models for the experimental data. S.S. wrote an initial draft of the manuscript. S.S.P., S.S. and N.T. wrote and edited the final versions of the manuscript, with input from all authors. Funding was acquired by S.S.P.

## Data and code availability

No original code reported for this study. Requests for further information and resources should be directed to and will be fulfilled by the lead contact, Steven S. Plotkin.

## Materials availability

All unique/stable reagents generated in this study are available from the lead contact, Steven S. Plotkin with a completed materials transfer agreement.

## Declaration of generative AI and AI-assisted technologies in the manuscript preparation process

During the preparation of this work, the authors used Claude Science in order to make figure drafts of Supplementary Figure 6B, C, G, H and I, which were subsequently modified to make the final versions. The authors also used ChatGPT for polishing parts of the methodology section and figure captions. After using these tools, the authors reviewed and edited the content and take full responsibility for the content of the published article.

## Materials and Methods

### Quantifying Mutability Along the Spike Sequence and Estimating Mutation Prevalence in the Population

To find conserved regions, we collected 19 beta-coronavirus sequences from the RefSeq dataset on NCBI. Out of the 19 sequences used, 6 affect humans. We then extracted the spike coding sequence from each virus and translated it to an amino acid sequence, which was then aligned using T-Coffee (in Expresso mode)^87^. This multiple sequence alignment was then used to compute the sequence entropy *S_α_* at each amino-acid site α, treating each of the 20 amino acids as its own category:

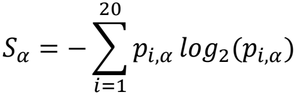

Gaps in the alignment were modeled as a uniform mixture of the 20 canonical amino acids. To illustrate by example, if at one position *α* in the 19 sequences there were 10 alanines, 7 valines, and two gaps, the corresponding probabilities *p_i,α_* would be 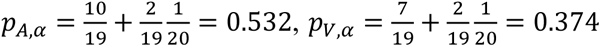, and for any other amino acid 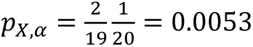. Thus, the probabilities over all amino acid types are normalized to unity: 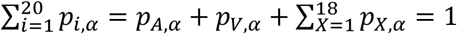, and the Shannon sequence entropy is thus *S_α_* = −*p_A_ ln p_A_* − *p_V_ ln p_V_* − 18 *p_X_ ln p_X_* ≈ 1.2. The two gaps in the sequence substantially increase the entropy. If instead the two gaps were alanine, the entropy at that position would be reduced to *S_α_* = −*p_A_ ln p_A_* − *p_V_ ln p_V_* ≈ 0.54.

Entropy values were plotted along the SARS-CoV-2 spike protein sequence and used as one of the criteria for identifying candidate regions for vaccine design. Because of the definition of entropy used here, introducing a new amino acid at a low-entropy site increases the entropy more than introducing the same change at a high-entropy site. Sites with entropy values below 1.5 bits were considered conserved across betacoronaviruses (see example above). Sequencing data from global SARS-CoV-2 variant surveillance programs were obtained from the GISAID EpiCoV database ^88^ (**Supplementary Figure 1E)**. Genome alignments available on 30 July 2022 were downloaded, and the spike-coding region was extracted and translated into protein sequences using in-house scripts together with the *seqtk* library ^89^. For each spike position, the frequency of every amino acid observed across all sequences was computed.

Sequence logos for the identified epitopes were generated using in-house scripts. For this analysis, we compiled 40 epidemiologically relevant SARS-CoV-2 variants **(Supplementary Table 3 and Supplementary Figure. 1A)** and 8 representative beta-coronaviruses **(Supplementary Figure. 1B)** from NCBI-derived sequences. Multiple sequence alignments were performed using Clustal Omega, and percent identity was calculated from the resulting alignments^90^. The phylogeny in Figure 1A follows Gorbalenya et al.^91^ and Lau et al.^92^.

### Calculation and structural mapping of antibody-accessible and solvent-accessible surface areas

Antibody-accessible surface area (AASA) for each residue was calculated from molecular dynamics (MD) trajectories of the SARS-CoV-2 spike glycoprotein–the glycosylated Folding@home spike MD trajectory and the D. E. Shaw Research spike MD trajectory 10897850–by using a spherical probe of radius 10 Å (1 nm) to approximate antibody accessibility. AASA was calculated for each residue and conformational snapshot and then averaged over the corresponding trajectory. For each trajectory, the resulting per-residue AASA values were independently smoothed using a moving average of a 5-residue window centered on the residue of interest (±2 residues), to reduce local fluctuations. The smoothed AASA profiles were then plotted vs. spike residue positions to identify regions accessible to antibodies and assess the accessibility of evolutionarily conserved epitopes using ChimeraX.

To quantify changes in solvent exposure associated with spike opening, solvent-accessible surface area (SASA) was calculated for each residue from the simulated open-state SARS-CoV-2 spike structure used in our previous study^21^ and the closed-state cryo-EM spike structure (PDB: 6ZWV). A solvent probe radius of 1.4 Å (0.14 nm) was used. The change in solvent accessibility was calculated for each residue as ΔSASA = SASA_open_ − SASA_closed_, with positive values indicating increased solvent exposure upon opening. Per-residue ΔSASA values were smoothed using an 11-residue moving window average (±5 residues) centered on the residue of interest to reduce local fluctuations. The smoothed values were then mapped onto the open-state spike structure from Garg et al.^21^ and visualized using a continuous colour gradient. For visualization, the color scale was truncated at approximately the 95th percentile of absolute ΔSASA values (−27.44 to +27.44 Å²), with values exceeding these limits saturated at the corresponding endpoints. The resulting structural representation highlights regional changes in solvent accessibility associated with spike opening.

### The design strategy and rationale of each S2 vaccine immunogen

We used the Rosetta3 suite^58^ to connect discontiguous peptide fragments into a single-chain scaffold that contained the target epitopes and was predicted to be stable. In total, 28 scaffolds were designed, and their computational assessment metrics are summarized in **Supplementary Table 1**.

From PDB structure 6VSB (Wuhan-Hu-1), we extracted the segments corresponding to conserved epitope residues 737–765 and 961–1010 (E1 and E2), yielding six discontiguous peptide fragments from the 3-chain spike protein. The engineered prolines present in 6VSB were reverted to their native amino acid identities (P986K and P987V) to restore the wild-type sequence. The 6 epitope fragments were patched together using five Rosetta-designed linkers generated with the *Remodel* and *FastDesign* modules in Rosetta. From the lowest-energy Rosetta design, we selected a 4-amino-acid linker (EEGD) and a 6-amino-acid linker (DGSNPV) as candidate linkers to use in a subset of the designs below.

The designed scaffolds fell into five structural classes, described further below: **(i)** single-repeat designs, **(ii)** three-repeat constructs with short linkers, **(iii)** canonical three-repeat constructs, **(iv)** funneled base three-repeat constructs, and **(v)** funneled base 2.5-repeat constructs. General schematics of the 1-repeat and 3 repeat designs are shown in **Supplementary Figure 2, and Supplementary Figure 1C and 1D**, and sequences of the 28 designed constructs are given **Supplementary Table 4**. Each successive category generally builds on the design principles and performance of the preceding one, as described below.

### Class I: single-repeat scaffold sequences Scaffold 1

#### Scaffold 1

Starting from the trimeric construct, we took a subset of this 3-repeat architecture consisting of a single repeat (one instance) of the S2 epitopes **(Supplementary Figure 2A)** that comprised residues 737–765 and 961–1010, connected by the 6-aa linker DGSNPV. We labelled this Scaffold 1.

#### Scaffold 2

Because several Omicron S2-region mutations overlap with the native sequence used in Scaffold 1, we incorporated three Omicron BA.1 mutations—N764K, N969K, and L981F—into Scaffold 1 **(Supplementary Figure 2B)**, to generate this updated construct.

#### Scaffolds 3 and 4

We sought to design scaffolds incorporating structured α-helical linkers to improve stability. Using the Omicron BA.1 spike structure (PDB: 7T9J), we extracted residues 737–765 and 961–1010 from chain A, yielding two discontinuous S2 epitope fragments E1 and E2, as before. The engineered prolines present in 7T9J were again reverted to their native residues, K986 and V987. Rosetta was then used to connect these fragments with either a longer 10-residue linker (Scaffold 3, **Supplementary Figure 2C**) or a longer 16-residue linker (Scaffold 4, **Supplementary Figure 2D**), both targeted towards a helix-turn-helix structure.

#### Scaffold 5

Spike in the later Omicron BA.4/5 strain reverted one above 3 mutations back to wild-type (F981L) and so contains only two of the above three mutations in the epitope region—N969K and N764K. These two substitutions were introduced into Scaffold 1 to generate the corresponding Omicron BA.4/5-matched scaffold.

#### Scaffold 6-10

Using the Omicron BA.4 spike structure (PDB: 7XNQ), we extracted epitope residues 737–765 and 961–1010 from chain A, yielding two discontinuous fragments. The engineered prolines present in 7XNQ were reverted to their native residues: P986K and P987V. Rosetta was then used to reconnect these fragments with a 6-residue linker (Scaffold sequence 6), a 10-residue helical linker (Scaffold sequences 7 and 8), or a 16-residue helix-turn-helix linker (Scaffold sequences 9 and 10).

### Class II: 3-repeat scaffold sequences with short linkers (α-helical linkers, extended termini, designed disulfide bond, circular permutation)

#### Scaffold 11

We designed S2 vaccine immunogens using the Omicron BA.1 spike structure (PDB: 7T9J). From this structure, we extracted E1 residues 742-759 for the 1st repeat, and 738–760 for the 2nd and 3rd repeats (**Supplementary Table 4**), and E2 residues and 968–100, yielding six discontiguous peptide fragments. These fragments were again connected using the Rosetta modules *Remodel* and *FastDesign*, with either a 21-residue linker (E1(repeat 1)-linker-E2(repeat 1)) or 20-residue linker (all others; see sequences in **Supplementary Table 4**). We also extended 17 residues to the N-terminus and 16 residues to the C-terminus. For both linkers and termini, we specified α-helical preferences during backbone design. Sequence optimization was then performed using Rosetta *FastDesign,* and structural prediction was then tested with *AlphaFold2*. *AlphaFold2* predicted that models in this category frequently displayed outward-projecting N-termini. We thus hypothesized that the disulfide bond near the N-terminus imposed structural strain. Consequently, the native sequence of the N-terminal epitope (738–760) was shortened by 4 amino acids to residues 742–759, eliminating the first disulfide bond **(Supplementary Figure 2E**). We then sought to introduce non-native disulfide bonds to compensate for this removal. Using the Rosetta *disulfidize* protocol, we identified buried residues F970 and G999 as good candidate residues for a stabilizing disulfide bond and introduced a non-native disulfide bond at that location (which occurs 3✕ in the scaffold: **Supplementary Figure 2E**). This non-native disulfide-bonding strategy was only applied to this scaffold class (Scaffolds sequences 11–12), because of the unknown potential complications in protein expression.

#### Scaffold 12

We observed that the C-terminal helix in Scaffold 11 was predicted to be buried to a degree larger than typical structures in the PDB, we decided to redesign a circular permutant of Scaffold 11 (see **Supplementary Table 4** for sequence design) wherein the terminal helices were relocated closer to the protein surface (**Supplementary Figure 2F**). The cyclic permuted termini are retained in all the downstream (higher number) scaffolds.

### Class III: 3-repeat scaffold sequences (native disulfide bond, lengthened linkers, alanine restraints)

#### Scaffold 13-16

We hypothesized that lengthening the linkers to have more tertiary contacts could increase stability and allow us to reintroduce the native disulfide bond at the N-terminus. We thus used Rosetta *Remodel* to lengthen the designed linkers in Scaffold 12 to either 26aa or 28aa (**Supplementary Figure 2G and Supplementary Table 4**). Designed extensions of the N- and C-termini were maintained as in Scaffold 12. The sequence remained circularly permuted. The native disulfide bond was restored in E1(repeat 1), while the designed non-native disulfides in the Class II scaffolds were all removed.

In addition, we wished to prevent the overrepresentation of alanine in the core of the protein, which is a known issue in some Rosetta designed proteins that could induce over-compact, non-native core structures for the designed portion of the scaffold^93^. To generate a series of designed scaffold sequences in this class, we varied the target alanine content (10%, 20%, or no alanine-content restraint). Rosetta’s *AddHelixSequenceConstraints* mover was used to restrain alanine composition in helices through the *aa_composition* score term, with the target alanine fraction set by the *desired_alanine_fraction* module. Scaffold 13 was designed with a 10% alanine restraint, Scaffold 14 with a 20% restraint, and Scaffolds 15 and 16 without any alanine restraint. The resulting alanine content in the designed portions of the scaffolds were as follows: Scaffold 13: 14%, Scaffold 14: 16.5%, Scaffold 15: 24.1%, Scaffold 16: 21%. Constructs with higher alanine content showed increased AlphaFold2 confidence, likely reflecting alanine’s propensity to promote α-helical structure. Notably, constructs without alanine restraints reached 20–25% alanine content, higher than the restrained designs, indicating that alanine was also favored by the Rosetta energy function. In fact, the unconstrained Scaffold 16 expressed well and became AEGIS13.

### Class IV: funneled base 3-repeat scaffold sequences

#### Scaffold 17-19

The designs in the class II and class III can be divided into two regions: a “*base”*, composed of *de novo*–designed helices, and a “*crown”*, composed of the native epitopes (**Supplementary Figure 2E-H**). We thus focused on designing an energetically funneled base-only domain. To do this, the discontinuous helices arising by selecting the base region only were connected into a single chain using six designed loops (**Supplementary Figure 2I),** and the resulting construct was *FastDesigned* with a 20% target alanine-content restraint. Based on low Rosetta energies and high AlphaFold/RoseTTAFold confidence, we selected 140 base-only designs for energy-funnel evaluation using Rosetta *AbinitioRelax*. The sequences of the 8 constructs with the highest *Pnear* values (**Supplementary Table 2**) were then selected and integrated with the epitope crown by removing the designed linkers and adding the epitope sequences in their place (**Supplementary Figure 2H)**. The 8 base-only designed sequences were also used in the next design category (Class V). To combine the most funneled base-only sequences with the crown, we applied *FastDesign* to Scaffold 15 while constraining the side-chain identities of the base region to match those of the selected base-only designs (and leaving the viral epitope sequences unchanged), but letting the residues at the base–crown boundary and those in the terminal helices be unconstrained and available for design. Our logic was that boundary residues are critical for smooth structural transitions, and terminal helices are often loosely packed in the lowest-energy *AbinitioRelax* models. Constructs with the highest *RoseTTAFold* GDT scores, which provided the clearest distinction among candidates, were designated as Scaffolds 17–19. After expression, Scaffold 17 became immunogen AEGIS4.

### Class V: funneled base 2.5-repeat with engineered termini

We observed that *RoseTTAFold*-predicted structures in the Class IV funneled base 3-repeat category often showed reduced similarity to the designed model at both termini. Therefore, in addition to combining funneled base-only constructs with Scaffold 15, we also sought to engineer both termini to improve the *RoseTTAFold* GDT score. As well, to examine its improvement in stability, we also introduced two proline mutations at positions K986P and V987P (except Scaffold 22) within the epitope hinge, for the N-terminal-most repeat of epitope E2 only, i.e. the two C-terminal repeats of epitope E2 still contained K986 and V987. At the C-terminus, the disulfide-rich region containing epitope E1 was completely removed, so that these scaffolds contain only 2 repeats of the epitope E1 (**Supplementary Figure 2J-L**). Several strategies were implemented around this general procedure, as described below.

#### Scaffold 20, 21

At the N-terminus, the inward-facing loop was replaced with a single α-helix (**Supplementary Figure 2J**).

#### Scaffold 22-26

Instead of removing the C-terminal disulfide-rich region as in Scaffolds 20 and 21, we replaced it with a compact *de novo*–designed helix-turn-helix motif (**Supplementary Figure 2K**). The N-terminal α-helix modification and the two stabilizing proline substitutions were applied in the same manner as in Scaffolds 20 and 21. Scaffold 22 is exceptional in this class as it contains no proline modifications for epitope E2 (but still only 2 repeats of epitope E1).

#### Scaffold 27

The non-native disulfide bonds that were introduced in Scaffold 11 were incorporated into Scaffold 20 to generate this design.

#### Scaffold 28

This design is as in Scaffolds 22-26, except for the backbones of the N- and C-terminal helices, which were derived from leucine-zipper structure PDB 4PXJ (**Supplementary Figure 2L**). Residues 986 and 987 in the N-terminal-most repeat of E2 are mutated back to K and V respectively. The first instance of E2 in Scaffold 28 is also truncated to run from V987-L1001.

### Cloning, screening for expression, and purification of synthetic protein constructs

Genes encoding designed scaffolded proteins were obtained as gene fragments from TWIST Bioscience and cloned into pET28a+ expression vector to generate His-tagged constructs for expression screening. These plasmids were propagated in E. coli *Ecloni* cells, and construct sequences were verified by either Sanger sequencing or Oxford Nanopore sequencing. Constructs were then transformed into shuffle or BL21 bacteria for small-scale expression testing. For constructs exhibiting detectable expression, His-tagged proteins were purified by Ni-NTA affinity chromatography. Constructs that expressed successfully were subsequently subcloned into a pET21a+-based expression vector containing a Strep-tag followed by a TEV protease cleavage site, enabling Strep-affinity purification and subsequent tag removal.

For large-scale expression, the AEGIS4 construct was expressed in E. coli SHuffle cells and AEGIS13 was expressed in E. coli BL21 cells, which were the bacterial strains that supported detectable soluble expression for each construct. Overnight cultures were grown in Luria-Bertani medium supplemented with 0.2% glucose, then used to inoculate Terrific Broth. Cultures were grown to an OD600 of approximately 0.6 and induced with 1 mM IPTG. Following induction, cultures were incubated at 25 °C and shaken at 300 rpm for 8 h for the SHuffle strain and 4 h for the BL21 strain. Cells were harvested by centrifugation and stored at −80 °C overnight.

Cell pellets were lysed in a buffer containing 50 mM Tris-HCl pH 7.5, 300 mM NaCl, 1 mM PMSF, 0.1% Triton X-100, 100 μg/mL lysozyme, and 30 U benzonase. Clarified lysates were passed through a 5 mL StrepTrap XT chromatography column, which was washed 5× with a wash buffer containing 50 mM Tris-HCl pH 7.5 and 300 mM NaCl. Bound proteins were eluted with 50 mM Tris-HCl pH 7.5, 300 mM NaCl, and 25 mM D-(+)-biotin. Purified proteins were buffer-exchanged into 30 mM Tris-HCl pH 7.5 and 150 mM NaCl using 10 kDa MW cutoff centrifugal filters (Microsep™ Advance Centrifugal Filter, Pall Laboratory) and stored at −20 °C.

For animal immunization, the Strep-tag was cleaved by overnight incubation with TEV protease (NEB Catalog No.: P8112S) at 4°C. Cleaved proteins were further purified by passage through Strep- and His-affinity columns to remove uncleaved protein, affinity tags, and TEV protease. Successfully purified AEGIS4 and AEGIS13 proteins were scaled up for further purification and detailed biophysical characterization. Co-expression with the GroEL-GroES chaperone plasmid was tested as a strategy to improve protein folding and expression, however it substantially reduced protein yield, and was not pursued further (data not shown).

### Cell culture and transfection

HEK293T and HEK293T-ACE2.TMPRSS2 cells were cultured in complete media (DMEM GlutaMAX™ (Gibco™ 10569044), 10% heat inactivated fetal bovine serum (Gibco™ 16140089) and 100 units of Penicillin-Streptomycin (Gibco™ 15140122)) at 37°C and 5% CO_2_. HEK293T-ACE2.TMPRSS2 cells were obtained through BEI Resources, NIAID, NIH: Homo sapiens Embryonic Kidney Epithelial Cells Expressing Transmembrane Protease, Serine 2 and Human Angiotensin-Converting Enzyme 2 [293T-ACE2.TMPRSS2 (mCherry)], NR-55293. Transfections for all variants used in the study were carried out using Lipofectamine LTX (Catalog No.: 15338100) as per manufacturer’s protocol. HEK293T cells (2×10^5^) were transfected with 2.5 µg of the pLEX307-DPP4 expression plasmid (Addgene plasmid #158453) using Lipofectamine LTX following the manufacturer’s instructions. After transfection, cells were subjected to selection with 400 μg G418 sulfate (Corning 61-234-RF) to enrich DPP4-expressing cells. HEK293T-DPP4 cells were subsequently expanded in a 100-mm culture dish.

### Animal immunization

Animal immunization was carried out by GenScript USA Inc. In brief, strep-tag cleaved AEGIS4 and AEGIS13 were validated for molecular weight and purity by SDS-PAGE in reducing conditions prior to immunization. Two New Zealand White rabbits per antigen were immunized independently by following a conventional three-injection protocol at an AAALAC- and OLAW-accredited facility. Immune responses were monitored by indirect ELISA using the immunized antigen, with Rabbit IgG included as a negative control. Post-immune serum from two rabbits vaccinated with different immunogens was collected, pooled and subjected to antigen-affinity purification for AEGIS4 and AEGIS13 separately.

### ELISA assay protocols

ELISA was performed with Maxisorp plates (Thermo Scientific™ 439454). Wells were coated with 100 uL of protein at a concentration of 5μg/ml in well by incubating overnight at 4°C. Following incubation, the wells were washed 3x with a wash buffer (50 mM Tris-HCl (pH7.5) and 0.05% Tween 20). 100 µL of StartingBlock blocking buffer (Thermo Scientific™ 37538) was added to each well and incubated for 1hr at 25°C. After 3 washes with washing buffer, 10-point dilutions (see main and supplemental figures for fold dilutions) of primary antibody were then added in each well and incubated for 1hr at 25°C. The wells were washed 3× with washing buffer, and 1:1000 dilution of goat anti-rabbit IgG HRP conjugated (Invitrogen A16104) was added to each well and incubated for 1hr at 25°C. The wells were washed again 3× with the wash buffer and 75 µL of 1-Step TMB-ELISA (Thermo Scientific™ 34029) was added. After necessary color development, the reaction was stopped using 75 µL of 2 M sulphuric acid and the absorbance relative to PBS background was measured at 450 nm. All assays were performed as 3 technical replicates. Binding curves were fit to estimate EC50 values.

### SDS-PAGE and Western Blot assay

SARS-CoV-2 S1 subunit (Catalog No.:10569-CV), SARS-CoV-2 S2 subunit (Catalog No.:10594-CV), HA (H1N1 strain, Catalog No.: 10973-HA), MERS-CoV (2P stabilized) (Catalog No.:10739-CV) and HCoV-OC43 spike glycoprotein (Catalog No.: 10989-CV) were procured from R&D Systems and HCoV-HKU1 (isolate N5) was obtained from Sino Biological (Cat: 40606-V08B). SARS-CoV-2 variants, SARS-CoV-1 and MERS-CoV were expressed from their respective plasmids in HEK293T cells, lysed and the whole cell lysates used for Western blotting. 2.5µg of purified protein samples was mixed with 4×Laemmli buffer (with β-Mercaptoethanol), heated at 95°C for 10 min, and resolved on pre-cast 4-20% SDS-PAGE gels using a 1x Tri-Glycine-SDS (TGS) running buffer at 150V for 45–60min. For non-denatured gel, the protein samples were mixed with 4×Laemmli buffer (without β-Mercaptoethanol) and resolved on pre-cast 4-20% SDS-PAGE gels using a 1x Tri-Glycine-SDS (TGS) running buffer at 150V for 45–60min. For Western blot assay, proteins were transferred onto PVDF membranes in a 1x transfer buffer containing 10% methanol at 100V for 1h at 4°C using a wet transfer system. The membrane was washed with TBS-T (1x TBS, 0.1% Tween-20), optionally stained with Ponceau S for QC, then blocked for 1h in the blocking buffer (Thermo Scientific™ SuperBlock™). After washing, membranes were incubated with primary antibodies (AEGIS4/13 pAbs, LY-CoV1404 (a kind donation from AbCellera Biologics Inc. Canada), GT263, RAY53, all at 1 mg/ml, were diluted 1:1000 in 5% skim milk in TBS-T overnight at 4°C. For lysed cells samples, anti-β-actin AC-15 (Catalog No.: AM4302) was added at 1:1000 dilution as an endogenous control. To test for binding of antigen-affinity purified antibodies raised from AEGIS4 and AEGIS13 immunization (i.e. AEGIS4/13 pAbs) to HA, MERS-CoV, OC43 and HCoV-HKU1, the primary antibodies were added at 1:500 dilution. The membranes were washed and incubated with goat anti-rabbit (Invitrogen™-Catalog No.A16104), or goat anti-mouse (Invitrogen™-Catalog No: 62-6520), or goat anti-human (Invitrogen™-Catalog No: A18817) HRP-conjugated secondary IgG antibodies matched to the primary antibody for 1h at room temperature. After final washes, blots were developed using the SuperSignal™ West Femto substrate and visualized by chemiluminescence.

### Immunocytochemistry assay

Glass coverslips were coated with Type I bovine collagen (Advanced Biomatrix Catalog No.: 5005) (1:10 dilution of 3 mg/mL stock in 1× PBS) by adding 500 µL per well in a 24 well plate and incubated overnight at 4°C. The coating solution was aspirated, wells were washed three times with sterile water, and 500 µL of complete media (see *Cell culture and transfection* section above) was added to each well. HEK293T cells were seeded at 3.5 × 10^4^ cells/well onto the collagen-coated coverslips and cultured for 24 h. Cells were then transfected with 0.5 μg of spike expressing plasmids (SARS-CoV-2 WT (Addgene plasmid #170442, Alpha (Addgene plasmid #185691), Delta (Addgene plasmid #185593), XBB (Addgene plasmid #195287), SARS-CoV-1 (Addgene plasmid #170447), MERS-CoV (a generous gift from Dr. Arinjay Banerjee, VIDO)) using Lipofectamine LTX as per manufacture protocol and incubated for 48 h to allow protein expression. Untransfected cells were maintained in separate wells to correct for background fluorescence. Cells were rinsed once with 1x PBS and fixed with 4% paraformaldehyde (PFA) in PBS for 15 min at room temperature. Following fixation, cells were treated with 20 mM glycine (in 1x PBS) for 10 min to quench PFA and permeabilized with 0.3% Triton X-100 (in 1x PBS) for 10 min. Cells were then incubated in a blocking buffer (2% BSA and 0.1% Triton X-100 in PBST) for 30 min at room temperature. Primary antibodies including anti-β-actin (Invitrogen™-Catalog No. PA5-143810) diluted in the blocking buffer (1:1000) were applied overnight at 4°C. The next day, cells were washed three times for 10 min each in PBST (0.1% Triton X-100 in PBS) and incubated with species-specific secondary antibodies (1:1000) with Alexa fluoroprobes (For AEGIS4/13-Goat anti-Rabbit IgG (H+L) Cross-Adsorbed Secondary Antibody, Alexa Fluor™ 488 (Invitrogen™-Catalog No.A-11008), for LY-CoV1404-Goat anti-Human IgG (H+L) Cross-Adsorbed Secondary Antibody, Alexa Fluor™ Plus 594 (Invitrogen™-Catalog No.A48278), for β-actin-Goat anti-Chicken IgY (H+L) Secondary Antibody, Alexa Fluor™ 647 (Invitrogen™-Catalog No.A-21449), for MERS-3873 (Invitrogen™-Catalog No.MA5-47529)-Goat anti-Mouse IgG (H+L) Cross-Adsorbed Secondary Antibody, Alexa Fluor™ 594 (Invitrogen™-Catalog No.A-11005) for 30 min at room temperature in the dark. Secondary antibodies were aspirated, and cells were washed three additional times for 10 min each in PBST. Coverslips were mounted onto glass slides using an antifade mounting medium containing DAPI (Thermo Scientific™ P36966) and stored at 4°C protected from light overnight and imaged the next day. Imaging was performed on a Nikon AX laser-scanning confocal microscope configured on a stage-motorized Ti2-E inverted microscope stand. Excitation was provided by a solid-state 4-line laser unit (405, 488, 561, and 640 nm), and emission was collected for sequential images using a filter-based two-channel detector with high-sensitivity multi-alkali PMTs. The microscope was fitted with Plan Apochromat Lambda objectives (4×/0.20 NA, 10×/0.45 NA, 20×/0.80 NA) and a 40×/1.25 NA silicone-immersion objective. Image acquisition was performed using Nikon NIS-Elements Confocal software on an HP Z4 workstation with an NVIDIA RTX4000 GPU. Quantification of fluorescence signals by measuring the integrated density of each AEGIS4/13, LY-CoV1404 and MERS-3873 panels using Fiji ImageJ software.

### Thermal and urea denaturation studies

Denaturation of AEGIS4 and AEGIS13 was monitored using 8-anilinonaphthalene-1-sulfonic acid (ANS). Protein samples (1 µM in Tris–NaCl buffer, pH 7.4) were incubated in 0–8 M urea for 1 h. ANS was added to each sample at a final concentration of 20 µM in black 96-well plates (Greiner Bio-One, Cat. No. 655209). Fluorescence was measured using an Agilent BioTek Synergy H1 plate reader in top-read mode with excitation at 375 nm and emission recorded at 465 nm. For thermal denaturation, samples were incubated at temperatures from 30 °C to 100 °C for 10 min using a thermocycler, and fluorescence was recorded under identical settings on an Agilent BioTek Synergy H1 plate reader. Fraction denatured (F_D_) was calculated by normalizing fluorescence to the signal of non-denatured protein, and the free energy of unfolding in water (ΔG°_W_) was obtained from the y-intercept in ΔG° (calculated from equation below) vs [Urea]. All assays were performed in triplicate.

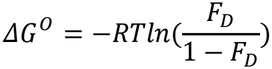

### Circular Dichroism Spectroscopy

Circular dichroism (CD) spectra were collected on a Jasco J-815 spectropolarimeter equipped with a water-cooled xenon arc lamp and operated under continuous nitrogen purge. Measurements for AEGIS4 and AEGIS13 were performed at a final concentration of 3 µM (determined using Nanodrop) in Tris–NaCl buffer (30 mM Tris-HCl and 150 mM NaCl), pH 7.5 using a 1 mm UV-grade quartz cuvette, and far-UV spectra were recorded from 190–250 nm at 25 °C with a data pitch of 1 nm, a scanning speed of 100 nm min⁻¹, and three accumulations per sample. Buffer baselines were acquired under identical conditions and subtracted from sample spectra prior to analysis. Secondary-structure deconvolution was carried out using the DichroWeb server with the CONTIN algorithm and Reference Set 7, with all other parameters maintained at default settings. For thermal denaturation experiments, samples were placed in a 1 mm UV-grade quartz cuvette, and spectra were collected with a 0.5 nm data pitch and three accumulations at each temperature following equilibration for 1min. Samples were heated from 25 °C to 95 °C. Ellipticity values were monitored at the wavelength of maximal secondary-structure sensitivity (222 nm) to generate thermal unfolding profiles and melting temperatures.

### Pseudovirus generation

Single-round lentiviral pseudoviruses pseudotyped with Δ18 β-coronavirus spike proteins were generated in HEK293T cells as described previously in Crawford et al., 2020^94^. Briefly, HEK293T cells were seeded in a 6 well plate at a density of 5×10^5^ cells per well and transfected with 1μg of luciferase-IRES-ZsGreen (BEI catalog number NR-52516), 0.22 μg each of HDM-Hgpm2 (BEI catalog number NR-52517), pRC-CMV-Rev1b (BEI catalog number NR-52519), and HDM-tat1b (BEI catalog number NR-52518), and 0.34 μg of Δ18 strain-specific β-coronavirus spike protein plasmids (SARS-CoV-2 WT (Addgene plasmid #170442, Alpha (Addgene plasmid #170451), Delta (Addgene plasmid #172320), XBB (Addgene plasmid #196585), SARS-CoV-1 (Addgene plasmid #170447). Plasmids were gifts from David Nemazee). After 18 hrs, media was replaced with fresh complete media (see *cell culture and transfection* section) and incubated at 37°C and 5% CO_2._ 60 hrs post transfection, pseudoviruses were harvested by centrifuging at 1000g and filtering the supernatant through a 0.45 μm SFCA low protein-binding filter. The pseudovirus-containing supernatants were then aliquoted and frozen at −80°C until further use. Pseudovirus-containing supernatants were subjected to a maximum of 2 freeze thaw cycles.

### Pseudovirus neutralization assay

Plates (96 well; Thermo Scientific™ 12-566-70) were coated with 50μL of Type I bovine collagen (PureCol®) at a working concentration of 0.3 mg/mL, and incubated overnight at 4°C, then washed twice with 100μL Milli-Q water. HEK293T-ACE2 and HEK293T-DPP4 (see *cell culture and transfection)* cells were seeded at 1×10^4^ cells/well in 50μL complete media (see *cell culture and transfection* section) and cultured at 37°C with 5% CO_2_ until 70-80% confluent. Test antibodies underwent eight serial four-fold dilution steps (9 data points including the undiluted concentration) in 40 μL DMEM media in a clear 96-well plate (Corning Life Sciences 9017). For all studies except MERS-CoV pseudovirus neutralization study, LY-CoV1404 (1mg/ml) was serially diluted according to the following dilution series: 4,24,144,864,5184,31104,186624,1120000,6710000,4e+007 in DMEM media. For the MERS-CoV pseudovirus neutralization study, LY-CoV1404 (1mg/mL) and MERS-CoV monoclonal antibody AB_2942510 (100 μg/mL) were diluted in eight serial four-fold dilution steps (9 data points including the undiluted concentration). Untreated (no antibody) and untransfected (no pseudovirus) controls received 40μL and 100μL media, respectively. Pseudovirus stocks were normalized/diluted to ∼2–4 × 10^6^ RLU/mL before mixing with antibody dilutions to normalize reporter-particle input across assays, and 60μL was added to each well containing antibody dilution or control media. Pseudovirus stocks were incubated with antibody dilutions or control medium for 1 h at 37°C to allow virus–antibody complex formation. After 1 h, the pseudovirus-antibody mixture was transferred to the previously prepared HEK293T-ACE2 cells and incubated 37 °C for 48 h. Luciferase activity was measured using a Bright-Glo™ Luciferase Assay System; 15μL Bright-Glo reagent was added per well, incubated for 10 min. The lysate was transferred to white luminescence plates (LUMITRAC™), and luminescence was read (top read with integration time of 1 s) using Agilent Biotek Synergy H1. All assays were performed in technical triplicate. Percent neutralization was calculated using the equation below. Neutralization curves were fit to determine 50% Neutralization dilution (ND50).

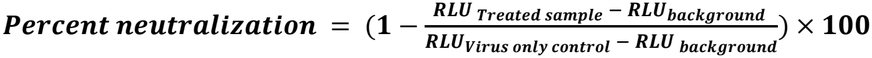

### Proline mutation studies by Flow Cytometry

To quantify cell surface expression of SARS-CoV-2 spike and assess antibody binding, an N-terminal myc-tag(EQKLISEEDL)+GGGGS linker was introduced after the signal peptide into the pcDNA3.3_CoV2_D18 spike construct by PCR amplification using tag-encoding primers Forward primer: TTGGGTGGCGGTGGGTCATGTGTGAACCTGACCACCAGG; Reverse Primer: GTCCTCTTCAGAAATAAGCTTTTGTTCCTGGCTGGACACCAGTGGCAG), followed by KLD-mediated ligation and transformation into E. coli (*E. cloni*). The modified WT-myc plasmid served as the template for cumulative introduction of stabilizing proline substitutions in the order V987P, K986P, A942P, A899P, A892P and F817P which includes the 2P and 6P variants, as well as the KV-4P construct (A942P, A899P, A892P and F817P). Site-directed mutagenesis using Q5 high-fidelity polymerase and overlapping primers was performed to generate the variants. All constructs were verified by nanopore sequencing prior to use. HEK293T cells were transfected with 2.5 μg of each plasmid and Lipofectamine LTX as per manufacture protocol to express cell-surface spike mutants and scraped 48 h post-transfection. For flow cytometric analysis, 1×10^5^ cells were incubated with 100 μl of 1μg/ml primary antibodies (LY-CoV1404, GT263, RAY53, T01KHu, AEGIS4, AEGIS13 pAb and 1A9) diluted in PBSA (1% BSA in 1xPBS) for 1 h at room temperature, centrifuged at 500g and washed twice with 200 μL PBSA, and subsequently stained with anti-Myc-FITC (Miltenyi Biotech Catalog no. 130-116-485) (to quantify the level of spike expression) and 1μg/ml anti-human (LY-CoV1404,T01KHu and RAY53), anti-mouse (GT263 and 1A9), or anti-rabbit (AEGIS4 and AEGIS13)-Alexa-594 secondary antibodies depending on the species-specific IgG (see *Immunocytochemistry assay* section for catalog no.) for 45 min. During the study, we observed that the RBD-targeting antibodies LY-CoV1404 and T01KHu competed with anti-Myc-FITC binding, reducing anti-Myc signal by up to 67% **(Supplementary Fig. 6E**). Altering the order of antibody addition did not meaningfully change the extent of competition (**Supplementary Fig. 6F**). Consequently, for LY-CoV1404 and T01KHu, cells were labelled with anti-Myc-FITC (Invitrogen, Cat. No. 13-2511) and the respective mAbs in separate staining steps. The background-subtracted geometric mean of antibody binding signal was normalized to the background-subtracted geometric mean of anti-myc-FITC signal to control for expression differences (i.e. *Δ*GeoMFI (spike-binding Ab)/*Δ*GeoMFI (anti-myc-FITC for expression). A minimum of 3,000 myc-positive cells per variant (three technical replicates of 1,000 cells) were acquired on a CytoFLEX L analyzer (equipped with 405, 488, 561, and 633 nm lasers and 12 detection parameters). Data was analyzed using CytExpert.

To quantify epistasis (non-additivity), note that the difference in the effect of 4P on the 2P vs. WT background ((ln(6P)−ln(2P)) − (ln(4P)−ln(WT))) is equal to the difference in the effect of 2P on the 4P vs. WT background ((ln(6P)−ln(4P)) − (ln(2P)−ln(WT))), and can be quantified as ε = observed 6P − additive_predicted_6P = ln(6P) − (ln(2P)+ln(KV4P)−ln(WT)). Expressing non-additivity in the *losses* of binding relative to WT is given by (ln(WT)−ln(6P)) − [(ln(WT)−ln(2P)) + (ln(WT)−ln(KV4P))] = −*ε*.

### Variance in binding free energies from polyclonal vs. monoclonal neutralization curves

The theory for the effective Hill coefficient ℎ*_eff_* for a polyclonal mixture of mAbs is described in the Supplemental Materials. Given a monoclonal Hill function 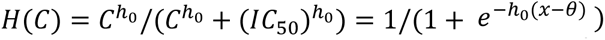 with variables described in the main text, the variance in neutralization potency free energies *Var_p_*[*ΔG°*] = *Var_p_*[*θ*] − *Var_p_*[*ln f*], where the *p*-weighted variance of *θ* for example is defined by ∑*_i_p_i_* (*θ_i_* – *<u>θ</u>*)^2^, and similarly for *ΔG°* and *ln f*. Since the variance of *θ* is related to the variance of the *IC*_50_ values, this relation can be rewritten in terms of the monoclonal and polyclonal Hill coefficients: 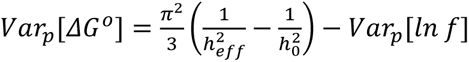. Specific values for *Var_p_* [*ΔG°*] are worked out in the Supplemental Materials for two hypothetical distributions of the abundance fractions *f_i_* (∑*_i_ f_i_* = 1) of antibodies in the polyclonal.

### Binding and expression cell surface display analysis

The signals due to the antibodies labelling expression *E* and binding *B* are proportional to the amount of expressed spike protamers *N* as *E* = *k_E_N* and *B* = *k_B_ ν_ep_ N f*, where *k_E_* and *k_B_* are proportionality constants, *ν_ep_* is the effective number of available epitopes per protamer, and *f* is the fraction of protamers bound by the primary antibody at concentration [*Ab*] (assuming all are detected by the secondary Ab in the assay). Modelling the binding fraction by a Langmuir isotherm *f* = [*Ab*]/([*Ab*] + *K_d_*) allows the dissociation rate to be predicted based on measurements of *B*/*E*.

