## Supplementary Figures for "*De novo* designed proteins can focus immune response to generate broadly neutralizing antibodies to β-Coronaviruses"

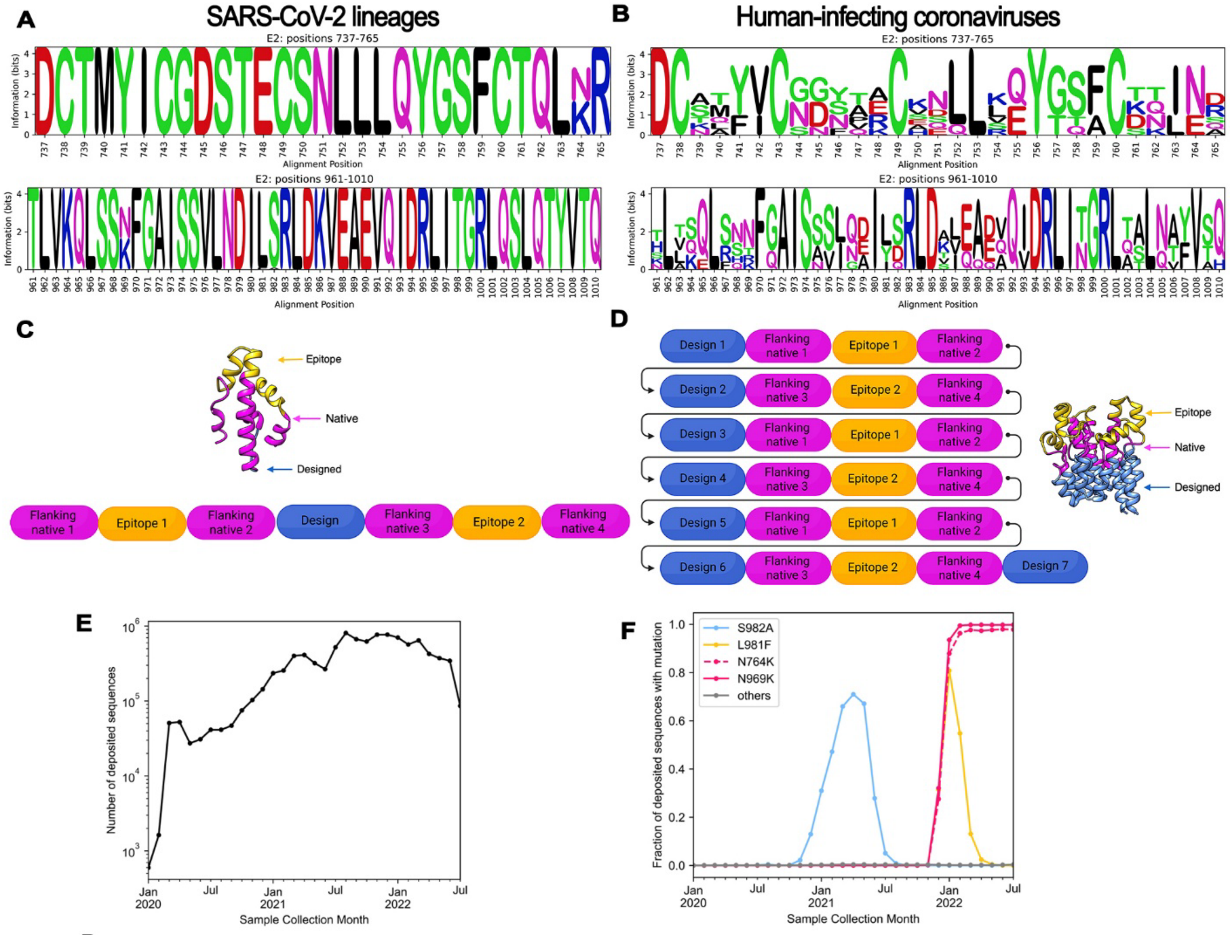


**Supplementary Figure 1**: **Sequence conservation, immunogen design, and epitope variability.**

**(A)** Sequence logo plots showing conservation of epitope regions E1 and E2 across 40 epidemiologically relevant SARS-CoV-2 lineages (*see supplementary table 3 for the list of 40 lineages*) **(B)** Sequence logo plots showing conservation of E1 and E2 across the seven human-infecting coronaviruses (*see supplementary table 3 for the list of 7 HCoVs).* (Hydrophobic (A, V, I, L, M, F, W) = black/dark; Polar (S, T, N, Q) = green; Positive charge (K, R, H) = blue; Negative charge (D, E) = red; Special residues (G, P, C, Y) = various colors. **C)** Schematic of Class I immunogen designs (sequences are given in supplementary table 4). **(D)** Schematic of Class II–V immunogen designs (sequences are given in supplementary table 4). **(E)** Number of SARS-CoV-2 sequences deposited in GISAID’s EpiCoV database at the time of immunogen design, plotted by sample collection date and binned monthly. **(F)** Fraction of sequences containing mutations within S2 epitope regions E1 (residues 737–965) and E2 (residues 961–1010) at the time of design. Residues 764 and 969 lie within the extended region surrounding the central residues 980–990.

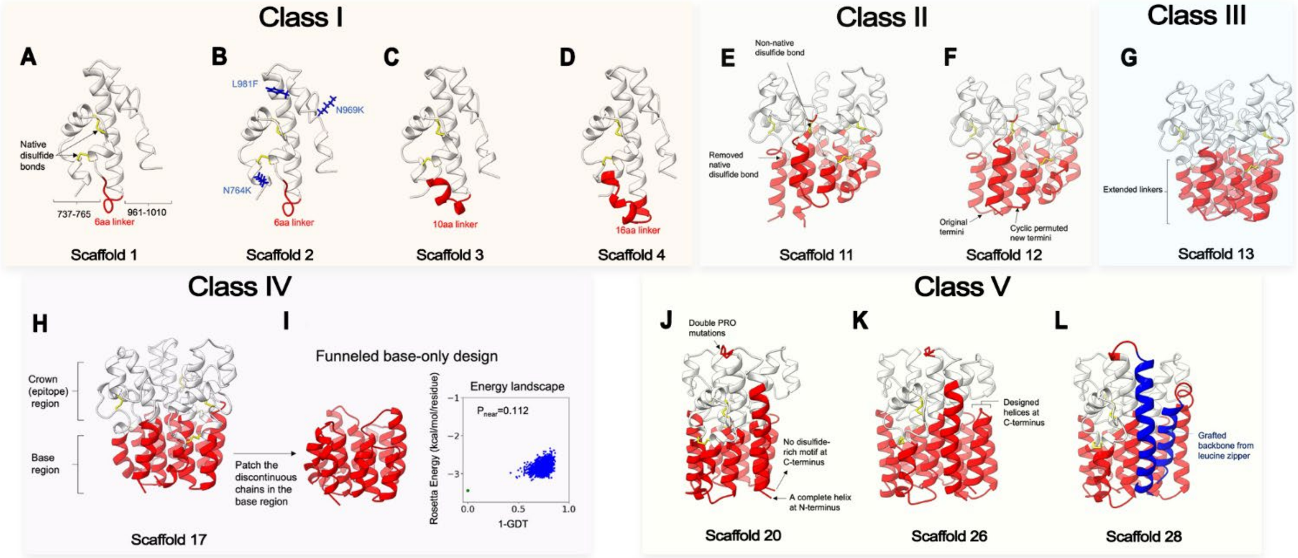


**Supplementary Figure 2: Representative designed scaffold structures in each class**. Native sequence regions are shown in white, and designed sequence regions are shown in red. **(A–D)** Representative designed class I structures. **(A)** Scaffold 1 contains two discontiguous epitope segments (residues 747–765 and 961–1010) and a 6aa linker. **(B)** Scaffold 2 incorporates three omicron BA.1 mutations as shown, which are retained in all subsequent scaffolds. **(C)** Scaffold 3 and **(D)** Scaffold 4 have structured helix-turn-helix linkers to improve stability. **Structural models of the designed scaffolds in class II and III.** **(E)** Scaffold 11 replaces the native SS-bond with a non-native SS-bond. **(F)** Scaffold 12 incorporates a cyclic permutation of the termini, which is retained in all downstream scaffold designs. **(G)** Scaffold 13 extends the length of the α-helix-forming linkers; A similar architecture is present in Scaffolds 14–19. Scaffold 16 became AEGIS13. **Structural representations of the Class IV funneled 3-repeat scaffolds.** **(H)** Scaffolds 17 (AEGIS4), 18 and 19 have two major components: the base and crown regions. **(I)** The base region was re-engineered into a continuous chain, allowing focused design of a base-only construct (left). A base-only model exhibiting a favorable energy funnel was chosen for integration into Scaffolds 17-19 (right). **Structural models of the Class V funneled 3-repeat scaffolds with engineered termini.** **(J)** Scaffold 20 (and Scaffold 21), derived from the general fold of Scaffolds 13–19, with three major modifications: substitution of the N-terminal helix-loop-helix with a full helix, removal of the C-terminal disulfide-rich segment, and incorporation of two proline mutations to enhance stability. **(K)** Scaffold 26 (and Scaffolds 22–25), which includes additional designed helices appended to the C-terminus. **(L)** Scaffold 28, whose termini were replaced with a leucine-zipper-derived motif (blue).

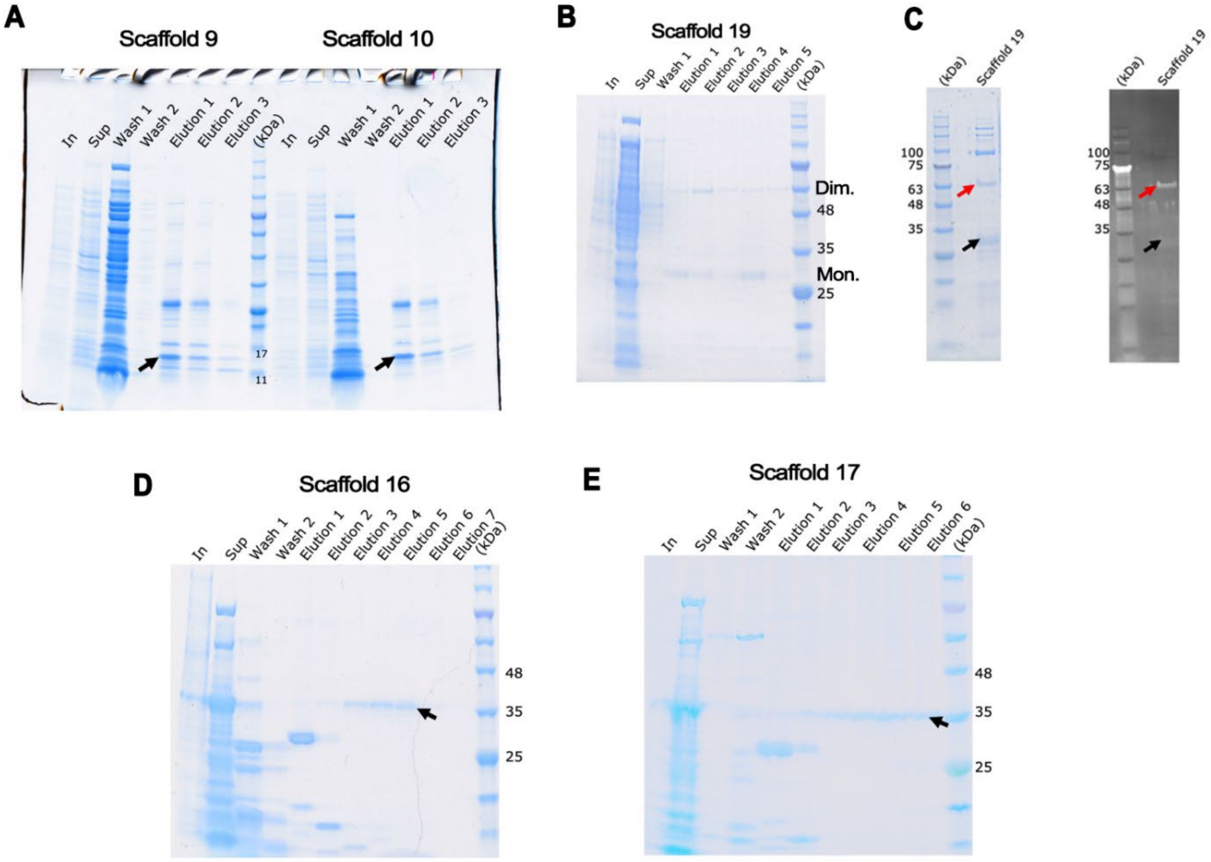


**Supplementary Figure 3: Overexpression and Ni-NTA affinity purification of designed scaffolds.** **(A)** SDS–PAGE analysis of purified Scaffold 9 and Scaffold 10. Arrows indicate the monomer mass, while oligomeric multiples of this mass are also present. **(B)** SDS–PAGE analysis of Scaffold 19. Mon. is monomer and Dim. is dimer. **(C)** Oligomer analysis of Scaffolds 19 by InstantBlue® coomassie protein staining (left) and InVision™ His-tag in-gel staining (right) are shown. Scaffold 19 is predominantly present as a dimer, indicated by red arrows. (**D)** SDS–PAGE analysis of Scaffold 16 (AEGIS13) **(E)** SDS–PAGE analysis of Scaffold 17 (AEGIS4). Expected molecular weights for each scaffold are marked by black arrows. All gels were run under non-reducing conditions.

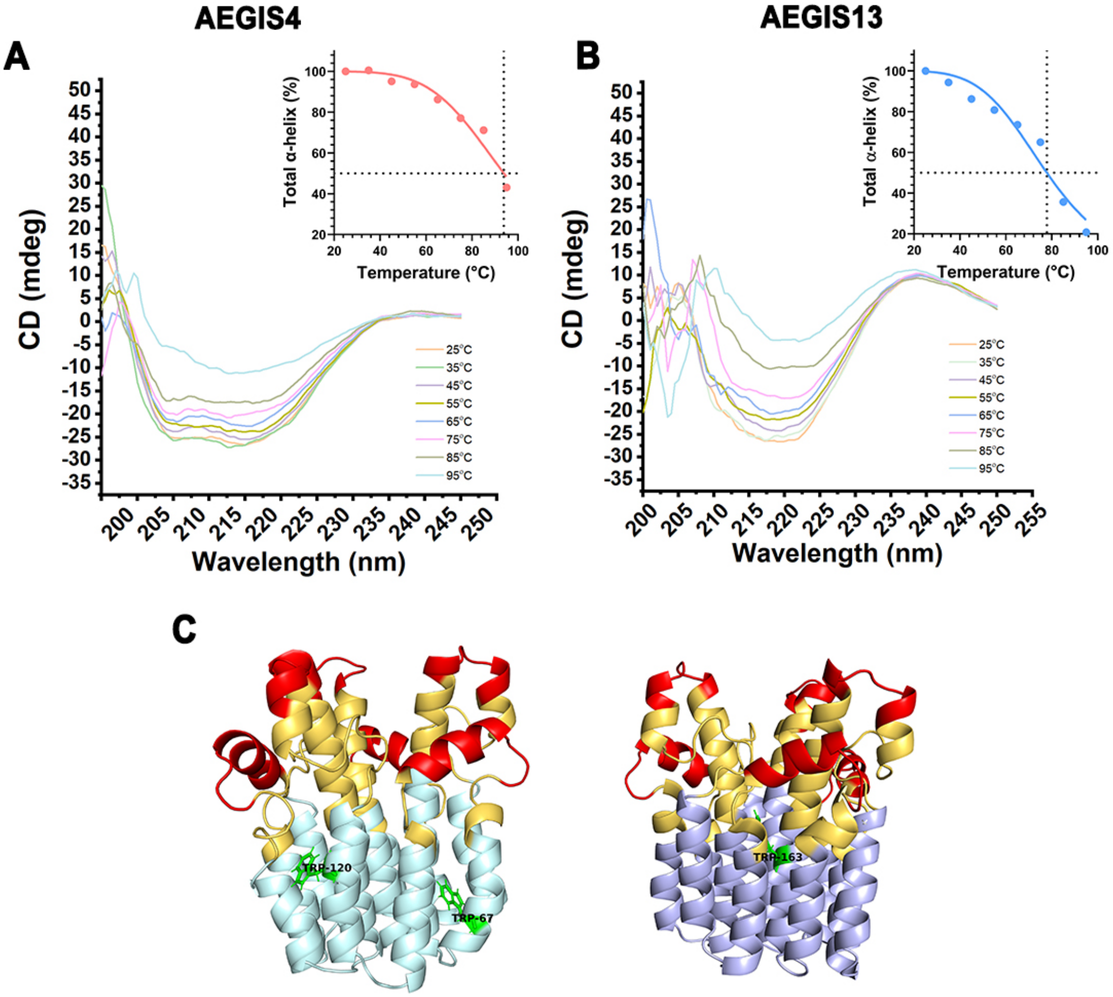


**Supplementary Figure 4: Thermal stability of AEGIS4 and AEGIS13. (A,B)** Temperature-dependent denaturation and renaturation of AEGIS4 and AEGIS13 measured by CD spectroscopy. Insets show the average percentage of α-helical content calculated from the CD spectra at each temperature; melting temperatures ($T_m$), defined as the point at which 50% of α-helical content was lost, were 93.8 °C for AEGIS4 and and 77.8 °C for AEGIS13. Refolded protein after cooling from 95 °C to 25 °C is shown in dark blue.(C) Locations of tryptophan residues in AEGIS4 (left) and AEGIS13 (right) show partial solvent exposure. Tryptophan residues are shown in green licorice representation. Lack of intrinsic Trp fluorescence due to surface exposure motivated our use of ANS instead of intrinsic fluorescence for denaturation studies.

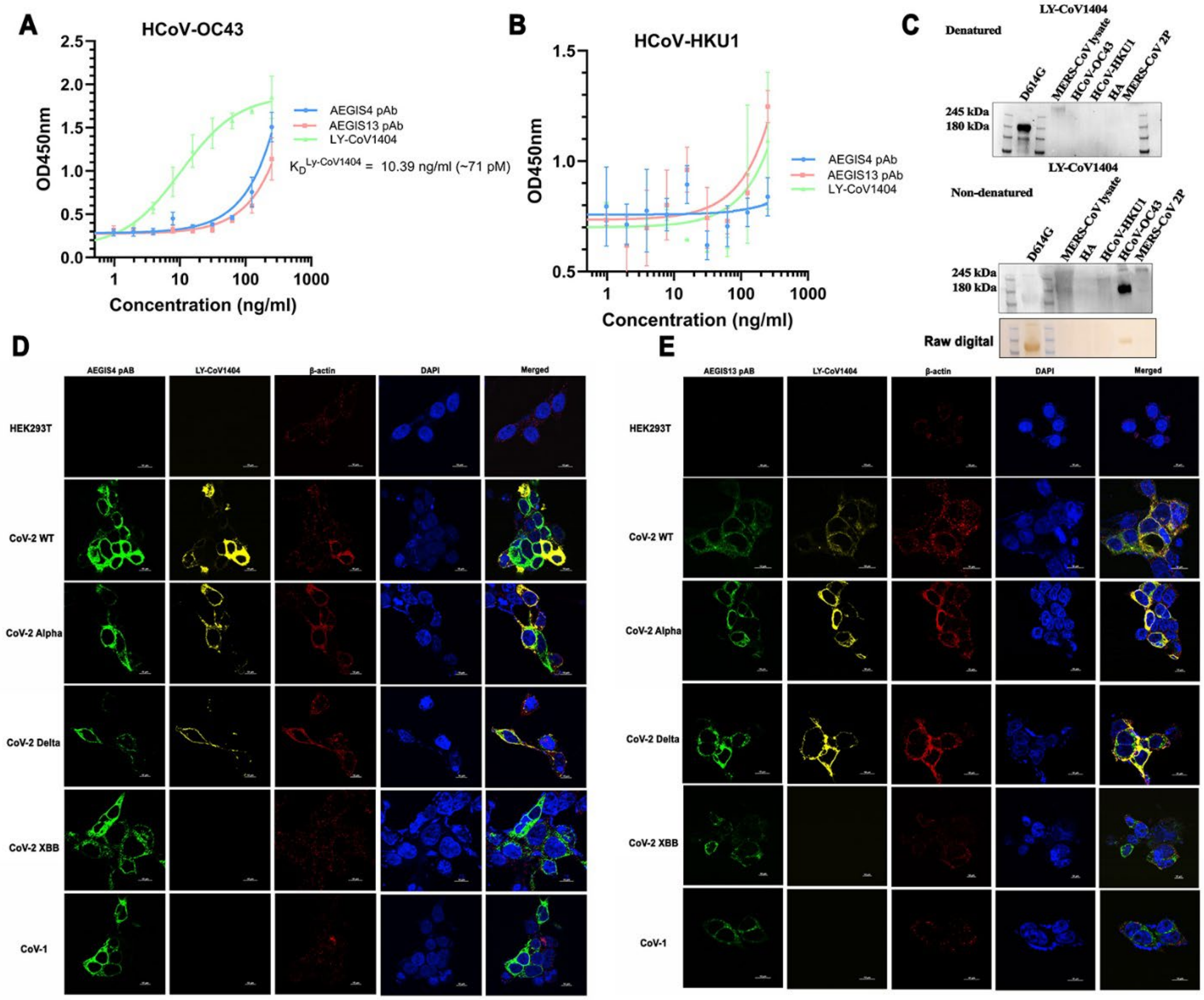


**Supplementary Figure 5: (A–B)** Indirect ELISA binding curves demonstrating AEGIS4 and AEGIS13 engagement with HCoV-OC43 **(A)** and HCoV-HKU1 **(B)**, supporting the Western blot results. AEGIS4 showed more modest binding than AEGIS13 to HCoV-HKU1. LY-CoV1404 also bound HCoV-OC43 with a dissociation constant (Kd) of 71 pM. **(C)** Western blot analysis of LY-CoV1404 binding to denatured (top) and non-denatured (bottom) spike proteins of SARS-CoV-2 D614G, MERS-CoV (cell lysate), HCoV-OC43, HCoV-HKU1, HA, and MERS-CoV 2P. Raw digital capture reveals signal burnout resulting from strong binding of LY-CoV1404 to non-denatured SARS-CoV-2 D614G and HCoV-OC43. **(D-E)** Immunocytochemistry of AEGIS4 and AEGIS13 binding to surface-expressed coronavirus spike proteins. HEK293T cells transiently expressing full-length spike proteins from SARS-CoV-2 (WT), Alpha, Delta, XBB, or SARS-CoV-1 were stained with AEGIS4 **(D)** or AEGIS13 **(E)** polyclonal antibodies. LY-CoV1404 was included as a benchmark SARS-CoV-2 antibody. Both AEGIS4 and AEGIS13 showed robust engagement across all SARS-CoV-2 variants tested, as well as SARS-CoV-1.

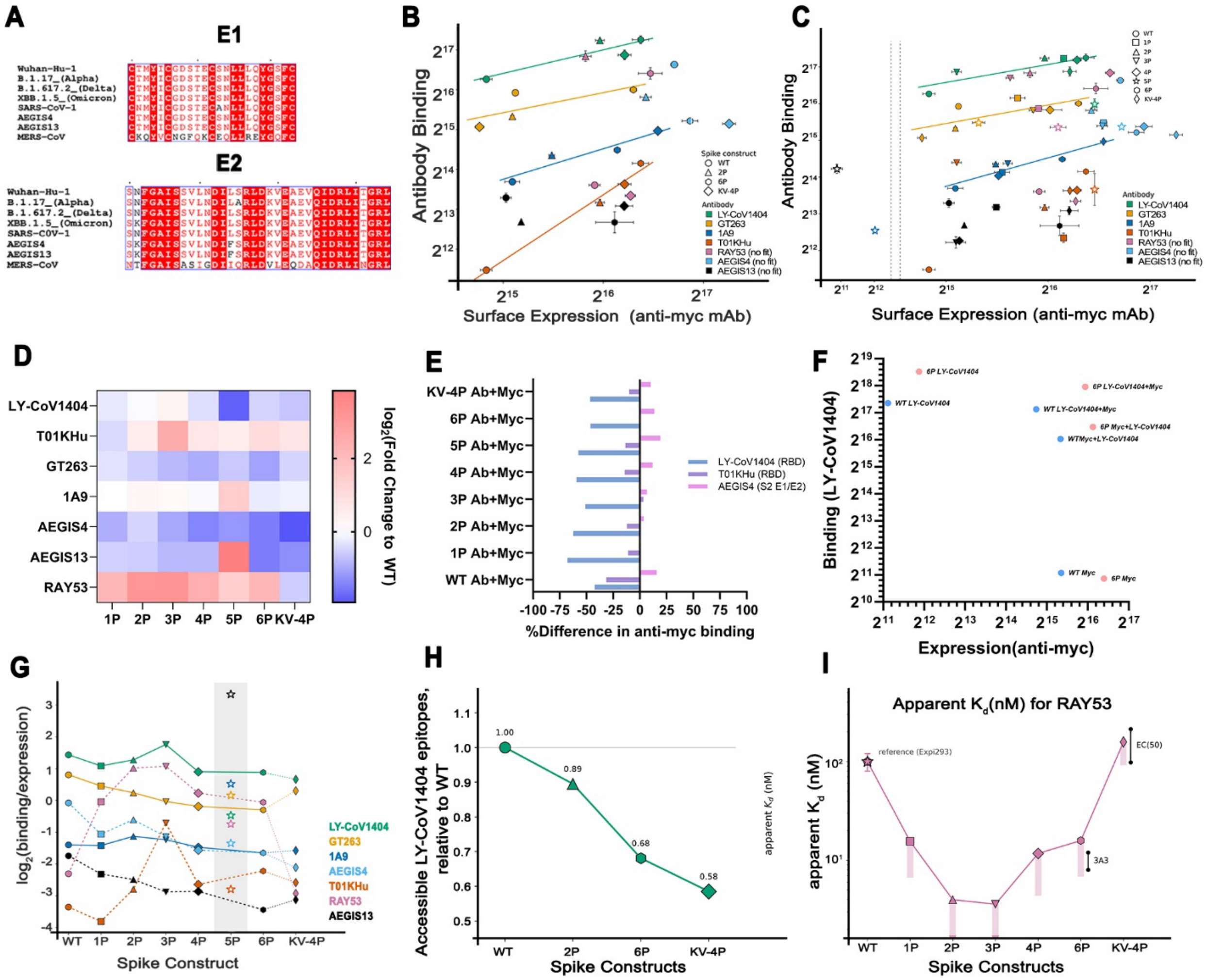


**Supplementary Figure 6**: Epitope conservation and binding landscapes of spike-targeting antibodies. **(A)** Multiple sequence alignment of conserved epitopes E1 and E2 in SARS-CoV-2 spike variants, SARS-CoV-1 spike, immunogens AEGIS 4/13, and MERS-CoV spike. **(B)** Binding landscape for antibodies studied to WT, 2P, 6P and KV-4P spike variants. Different variants are represented by distinct symbols, and symbol colour indicates the respective antibody binding. Linear fits are shown for antibodies whose binding correlates with expression. **(C)** Same as (B) but for all proline variants studied (legend). Linear correlation between binding and expression persists for 3 of the Abs. 5P failed to express in two of the Ab series. **(D)** Heatmap showing fold-change in antibody binding per spike expression relative to WT for all other variants. **(E)** The RBD-targeting antibodies LY-CoV1404 and T01KHu reduce anti-myc binding at the N-terminus to the proline variants, indicating interference or steric hindrance at that site. **(F)** LY-CoV1404 and the anti-myc antibody compete for binding to the RBD region, consistent with mutually exclusive epitope access (n.b. WT LY-CoV1404+Myc vs WT Myc+LY-CoV1404). Order in the data point labels is the order in which the antibodies were added. **(G)** Similar to panel (D), $\log_2$(B/E) is plotted for each monoclonal antibody vs. increasing prolines in the spike variants (WT, 1P–6P, and KV-4P). Solid lines connect antibodies with a well-determined expression–binding relationship, dashed lines those without. The 5P construct (shaded band, open symbols) is shown for completeness but excluded from quantitative comparison, due to its low/unreliable surface expression. Note that when plotted this way, the AEGIS antibodies show a distinct negative correlation with proline addition, with the biggest changes occurring for the initial proline, supporting proline interference of epitope engagement. **(H)** The known strong binding values for LY-CoV1404 predict nearly full occupancy of the available epitopes under the conditions of the experimental assay, such that the binding per expression for LY-CoV1404 reports on the fraction of available epitopes for each construct (Locations of proline substitutions should not occlude the RBD epitope). Values of the fraction of available epitopes relative to WT ($\nu_{ep}$(xP)/$\nu_{ep}$(WT)), are plotted for WT, 2P, 6P, and KV-4P. **(I)** Predicted $K_d$ for RAY53 across spike constructs, using the experimental value of $K_d$ on WT spike in expi293 cells as a reference. $K_d$ values are obtained by inverting the Langmuir isotherm using the measured B/E values for each construct (**see Supplementary Data 2**). Given a benchmark value of $K_d$ ≈100nM on WT spike, the values for the other variants may be obtained. Black vertical bars for 6P and KV-4P right indicate independently reported reference values ($EC_{50}$ and the 3A3 comparator) for scale. The red vertical shaded bars below the data points indicate the variability that would be present if the number of accessible epitopes was reduced similarly to the reduction in Ly-CoV1404 ($0.6 \le \nu_{ep} \le 1.0$). The trend is robust to this uncertainty. RAY53 affinity is ~25-fold higher for 2P and 3P spike than for WT or KV-4P, consistent with it having been raised against 2P-stabilized MERS-CoV immunogen.
