## Supplementary Tables and Data for "*De novo* designed proteins can focus immune response to generate broadly neutralizing antibodies to β-Coronaviruses"

**Supplementary Table 1:** Summary of computational performance metrics for the top-performing S2 scaffolds. Scaffolds are organized by structural class—1-repeat, 3-repeat with short linkers, 3-repeat, funneled 3-repeat, and funneled 3-repeat with engineered termini. NT: Not tested. Expression data for Scaffold 1, 9, 10,16, 17 and 19 is shown in supplementary figure 3.

| | Scaffold | Native portion | Alphafold GDT | Alphafold confidence | RoseTTAFold GDT | RoseTTAFold confidence | Omegafold GDT | Omegafold confidence | Overexpression |
|---|---|---|---|---|---|---|---|---|---|
| Class I | 1 | 0.929 | 0.692 | 84 | 0.433 | 0.621 | 0.332 | 86 | No |
| | 2 | 0.929 | 0.649 | 78 | 0.44 | 0.625 | 0.313 | 87 | No |
| | 3 | 0.888 | 0.984 | 86.8 | 0.51 | 0.707 | 0.391 | 89 | No |
| | 4 | 0.832 | 0.935 | 81.6 | 0.427 | 0.653 | 0.301 | 87 | NT |
| | 5 | 0.929 | 0.649 | 80.4 | 0.421 | 0.584 | 0.301 | 87 | No |
| | 6 | 0.929 | 0.616 | 82.8 | 0.4 | 0.576 | 0.334 | 84 | No |
| | 7 | 0.888 | 0.6 | 88.6 | 0.492 | 0.606 | 0.306 | 93 | No |
| | 8 | 0.888 | 0.84 | 80.8 | 0.411 | 0.61 | 0.326 | 83 | No |
| | 9 | 0.832 | 0.882 | 81.2 | 0.417 | 0.655 | 0.263 | 82 | Yes |
| | 10 | 0.832 | 0.688 | 84.2 | 0.528 | 0.656 | 0.326 | 90 | Yes |
| Class II | 11 | 0.533 | 0.837 | 88 | 0.175 | 0.601 | 0.217 | 46 | No |
| | 12 | 0.533 | 0.877 | 85.6 | 0.16 | 0.473 | 0.109 | 39 | NT |

| | | | | | | | | | |
|---|---|---|---|---|---|---|---|---|---|
| Class III | 13 | 0.521 | 0.871 | 78.4 | 0.277 | 0.541 | 0.465 | 57 | NT |
| | 14 | 0.521 | 0.839 | 76.6 | 0.195 | 0.575 | 0.57 | 52 | NT |
| | 15 | 0.521 | 0.896 | 78.6 | 0.27 | 0.538 | 0.624 | 54 | NT |
| | **16** | **0.521** | **0.884** | **81.6** | **0.163** | **0.692** | **0.544** | **53** | **Yes** |
| Class IV | **17** | **0.521** | **0.878** | **76** | **0.308** | **0.554** | **0.504** | **58** | **Yes** |
| | 18 | 0.521 | 0.563 | 75 | 0.283 | 0.575 | 0.381 | 51 | NT |
| | 19 | 0.521 | 0.778 | 74.2 | 0.294 | 0.539 | 0.414 | 64 | Yes |
| Class V | 20 | 0.48 | 0.758 | 77.8 | 0.261 | 0.546 | 0.389 | 49 | No |
| | 21 | 0.47 | 0.757 | 66 | 0.302 | 0.537 | 0.526 | 58 | NT |
| | 22 | 0.435 | 0.732 | 71.4 | 0.197 | 0.52 | 0.409 | 50 | NT |
| | 23 | 0.419 | 0.697 | 63.4 | 0.386 | 0.554 | 0.31 | 52 | NT |
| | 24 | 0.419 | 0.618 | 60.8 | 0.408 | 0.628 | 0.406 | 51 | No |
| | 25 | 0.419 | 0.546 | 77.8 | 0.378 | 0.523 | 0.426 | 49 | NT |
| | 26 | 0.419 | 0.804 | 59.6 | 0.409 | 0.578 | 0.628 | 59 | No |
| | 27 | 0.406 | 0.789 | 60.2 | 0.382 | 0.534 | 0.605 | 56 | NT |
| | 28 | 0.395 | 0.748 | 56.6 | 0.296 | 0.571 | 0.267 | 46 | NT |

**Supplementary Table 2:** Summary of the most funneled base-only regions derived from S2 scaffold designs, along with their computational assessment criteria. Reported values include GDT and model confidence scores from AlphaFold, RoseTTAFold, and OmegaFold, as well as the Pnear metric reflecting the depth and sharpness of the energy funnel.

| Base-only scaffold label | Alphafold GDT | Alphafold confidence | RoseTTAFold GDT | RoseTTAFold confidence | Omegafold GDT | Omegafold confidence | Pnear |
|---|---|---|---|---|---|---|---|
| 1 | 0.652 | 62.6 | 0.542 | 0.632 | 0.546 | 59 | 0.112 |
| 2 | 0.665 | 48.6 | 0.312 | 0.661 | 0.566 | 48 | 0.124 |
| 3 | 0.474 | 47 | 0.474 | 0.607 | 0.452 | 53 | 0.099 |
| 4 | 0.604 | 48.2 | 0.365 | 0.659 | 0.389 | 49 | 0.1 |
| 5 | 0.597 | 52.6 | 0.407 | 0.58 | 0.615 | 58 | 0.103 |
| 6 | 0.675 | 60.2 | 0.44 | 0.661 | 0.691 | 60 | 0.112 |
| 7 | 0.435 | 57.6 | 0.374 | 0.7 | 0.518 | 63 | 0.104 |
| 8 | 0.442 | 52.2 | 0.529 | 0.653 | 0.496 | 49 | 0.094 |

**Supplementary table 3:** Catalogue of 40 epidemiologically relevant SARS-CoV-2 lineages and human-infecting coronaviruses analyzed in this study for logo-plot generation and sequence-identity analysis.

| **SARS-CoV-2** | | **Human-infecting coronaviruses (HCoVs)** |
|---|---|---|
| **Nextstrain Clade** | **Pango Lineage** | |
| 20I (Alpha, V1) | B.1.1.7 | HCoV-NL63 |
| 20H (Beta, V2) | B.1.351 | HCoV-OC43 |
| 20J (Gamma, V3) | P.1 | HCoV-HKU1 |
| 21A (Delta) | B.1.617.2 | SARS-CoV-1 |
| 21B (Kappa) | B.1.617.1 | SARS-CoV-2 |
| 21C (Epsilon) | B.1.427, B.1.429 | MERS-CoV |
| 21D (Eta) | B.1.525 | HCoV-229E |
| 21F (Iota) | B.1.526 | |
| 21G (Lambda) | C.37 | |
| 21H (Mu) | B.1.621 | |
| 21K (Omicron) | BA.1 | |
| 21L (Omicron) | BA.2 | |
| 22A (Omicron) | BA.4 | |
| 22B (Omicron) | BA.5 | |

| | |
| --- | --- |
| 22C (Omicron) | BA.2.12.1 |
| 22D (Omicron) | BA.2.75 |
| 22E (Omicron) | BQ.1 |
| 22F (Omicron) | XBB |
| 23A (Omicron) | XBB.1.5 |
| 23B (Omicron) | XBB.1.16 |
| 23C (Omicron) | CH.1.1 |
| 23D (Omicron) | XBB.1.9 |
| 23E (Omicron) | XBB.2.3 |
| 23F (Omicron) | EG.5.1 |
| 23G (Omicron) | XBB.1.5.70 |
| 23H (Omicron) | HK.3 |
| 23I (Omicron) | BA.2.86 |
| 24A (Omicron) | JN.1 |
| 24B (Omicron) | JN.1.11.1 |
| 24C (Omicron) | KP.3 |
| 20E (EU1) | B.1.177 |
| 20B/S:732A | B.1.1.519 |

| | |
| --- | --- |
| 20A/S:126A | B.1.620 |
| 20A.EU2 | B.1.160 |
| 20A/S:439K | B.1.258 |
| 20A/S:98F | B.1.221 |
| 20C/S:80Y | B.1.367 |
| 20B/S:626S | B.1.1.277 |
| 20B/S:1122L | B.1.1.302 |

**Supplementary table 4:** Overview of the 16 computationally designed scaffolds chosen for their high-confidence predicted structures. The table lists the linkage architecture and complete sequences for each construct. Sequence elements are color-coded to highlight different regions: flanking native spike residues (pink), the putative conserved epitopes (orange), and de novo designed scaffold regions (light blue). Point mutations (disulfide bonded cysteines and prolines) introduced to enhance stability are shown in red. Native disulfide bonded cysteines (C738–C760 and C743–C749 in spike) are underlined.

| Class | Scaffold | Linkage Pattern | Sequence |
| --- | --- | --- | --- |
| I | 1 | 961-1010, 6aa design, 737-765 | TLVKQLSSNFGAISSVLNDILSRLDKVEAEVQIDRLITGRLQSLQTYVTQDGSNPVDCTMYICGDSTECSNLLLQYGSFCTQLNR |
| | 2 | 961-1010, 6aa design, 737-765 | TLVKQLSSKFGAISSVLNDIFSRLDKVEAEVQIDRLITGRLQSLQTYVTQDGSNPVDCTMYICGDSTECSNLLLQYGSFCTQLKR |
| | 3 | 961-1010, 10aa design, 737-765 | TLVKQLSSKFGAISSVLNDIFSRLDKVEAEVQIDRLITGRLQSLQTYVTQDPRHREEIAEDCTMYICGDSTECSNLLLQYGSFCTQLKR |

| | | | |
|---|---|---|---|
| | 4 | 961-1010, 16aa linker, 737-765 | TLVKQLSSKFGAISSVLNDIFSRLDKVEAEVQIDRLITGRLQSLQTYVTQKKKKDGDEREVKKAEEDCTMYICGDSTECSNLLLQYGSFCTQLKR |
| | 5 | 961-1010, 6aa design, 737-765 | TLVKQLSSKFGAISSVLNDILSRLDKVEAEVQIDRLITGRLQSLQTYVTQDGSNPVDCTMYICGDSTECSNLLLQYGSFCTQLKR |
| | 6 | 961-1010, 6aa design, 737-765 | TLVKQLSSKFGAISSVLNDILSRLDKVEAEVQIDRLITGRLQSLQTYVTQVPNAKADCTMYICGDSTECSNLLLQYGSFCTQLKR |
| | 7 | 961-1010, 10aa design, 737-765 | TLVKQLSSKFGAISSVLNDILSRLDKVEAEVQIDRLITGRLQSLQTYVTQNPTEAEEAEKDCTMYICGDSTECSNLLLQYGSFCTQLKR |
| | 8 | 961-1010, 10aa design, 737-765 | TLVKQLSSKFGAISSVLNDILSRLDKVEAEVQIDRLITGRLQSLQTYVTQNLDPEAAKKADCTMYICGDSTECSNLLLQYGSFCTQLKR |
| | 9 | 961-1010, 16aa design, 737-765 | TLVKQLSSKFGAISSVLNDILSRLDKVEAEVQIDRLITGRLQSLQTYVTQAKKQDDEEAKRKIKRDDCTMYICGDSTECSNLLLQYGSFCTQLKR |
| | 10 | 961-1010, 16aa design, 737-765 | TLVKQLSSKFGAISSVLNDILSRLDKVEAEVQIDRLITGRLQSLQTYVTQARQKGDEEALKEAKKYDCTMYICGDSTECSNLLLQYGSFCTQLKR |
| II | 11 | 17aa Nter, 742-759, 21aa design, 968-1001(disulfidize), 20aa design, 738-760, 20aa design, 968-1001(disulfidize), 20aa design, 738-760, 20aa design, 968-1001(disulfidize), 16aa Cter | SKEEKYQKQARRLMQDAICGDSTECSNLLLQYGSFEEALERVHKGNWEEALRYMRNSKCGAISSVLNDIFSRLDKVEAEVQIDRLITCRLHWIFYIAAYAKEQAHEIKKKCTMYICGDSTECSNLLLQYGSFCEVIRYLARQDEEHLRRMARNSKCGAISSVLNDIFSRLDKVEAEVQIDRLITCRLAILLLAIAASEKLAEWFQKRCTMYICGDSTECSNLLLQYGSFCEIARYVKKQNWEEALKKARSSKCGAISSVLNDIFSRLDKVEAEVQIDRLITCRLLIALLIAYALWIRAKS |

| | | | |
|---|---|---|---|
| | | *968-1001(disulfidize) indicates that 970F and 999G were mutated to CYS and formed a disulfide bond | |
| | 12 | 14aa Nter, 968-1001(disulfidize), 30aa linker, 742-759, 21aa linker, 968-1001(disulfidize), 20aa linker, 738-760, 20aa linker, 968-1001(disulfidize), 20aa linker, 738-760, 9aa Cter | SEEWIRQALKIAKSSKCGAISSVLNDIFSRLDKVEAEVQIDRLITCRLLIALIIAFALRK<br>WSNDEERHEIARRYFRDWICGDSTECSNLLLQYGSFEKAYEYVKKGNWEEALKLI<br>KNSKCGAISSVLNDIFSRLDKVEAEVQIDRLITCRLRWIWWIAAHAKEQAHEIKKKC<br>TMYICGDSTECSNLLLQYGSFCEIIRYLARKDLEKLYKIARRSKCGAISSVLNDIFSR<br>LDKVEAEVQIDRLITCRLAILLLALAISEEWAEEFKKRCTMYICGDSTECSNLLLQY<br>GSFCEVAEYIRRA |
| III | 13 | 14aa Nter, 968-1001, 26aa linker, 738-760, 28aa linker, 968-1001, 26aa linker, 738-760, 28aa linker, 968-1001, 26aa linker, 738-760, 9aa Cter | DEEALKLLLKAFKDSKFGAISSVLNDIFSRLDKVEAEVQIDRLITGRLIALLAALILAL<br>AKGDPEEYAKLIKKFCTMYICGDSTECSNLLLQYGSFCELIELIAKLIKKGNWEEAA<br>KRISEKIKRSKFGAISSVLNDIFSRLDKVEAEVQIDRLITGRLQFLWAAAFAAAAARA<br>NEEVAKYFRKACTMYICGDSTECSNLLLQYGSFCEALRLAAEAAKKGNFEEIAQK<br>VAKKLSQSKFGAISSVLNDIFSRLDKVEAEVQIDRLITGRLAALLLALIAALAYRHDE<br>ELAKKARKWCTMYICGDSTECSNLLLQYGSFCEAIEYARRA |
| | 14 | 14aa Nter,<br>968-1001, 26aa linker, 738-760, 28aa linker,<br>968-1001, 26aa linker, 738-760, 28aa linker,<br>968-1001, 26aa linker, 738-760, | NPEELKKLLKAAKDSKFGAISSVLNDIFSRLDKVEAEVQIDRLITGRLIALLAAAIAAA<br>AYGNAEEYAKYLKEACTMYICGDSTECSNLLLQYGSFCEIIEHAAKYLKRGDAEEL<br>AKHALRLAKESKFGAISSVLNDIFSRLDKVEAEVQIDRLITGRLILFWAIAALIAAARK<br>NEEAVEIARRGCTMYICGDSTECSNLLLQYGSFCEAAQYLAEAAKKGNVEEALHK<br>ALKRLATSKFGAISSVLNDIFSRLDKVEAEVQIDRLITGRLAAAIFLAALLAALKGDE<br>EYARRALKACTMYICGDSTECSNLLLQYGSFCEIAEYARRA |

| | | | |
|---|---|---|---|
| | | 9aa Cter | |
| | 15 | 14aa Nter,<br>968-1001, 26aa linker, 738-760, 28aa linker,<br>968-1001, 26aa linker, 738-760, 28aa linker,<br>968-1001, 26aa linker, 738-760,<br>9aa Cter | DPEAAKAIAKAAADSKFGAISSVLNDIFSRLDKVEAEVQIDRLITGRLAAVAAAAVAV<br>AAAGNAEEAAKFAKEACTMYICGDSTECSNLLLQYGSFCEALRIAAEAAERGDAE<br>KAAKEAAEAAARSKFGAISSVLNDIFSRLDKVEAEVQIDRLITGRLILIWAIAAIIAAVA<br>KNPEAAKYAAKACTMYICGDSTECSNLLLQYGSFCEVAKAFAKAAEEGDFKKAAE<br>EAAEAVAKSKFGAISSVLNDIFSRLDKVEAEVQIDRLITGRLAAALIAAALAVAATHD<br>PEAAKLAKKWCTMYICGDSTECSNLLLQYGSFCEAAEYALHA |
| | **16**<br>**(AEGIS 13)** | 14aa Nter,<br>968-1001, 26aa linker, 738-760, 28aa linker,<br>968-1001, 26aa linker, 738-760, 28aa linker,<br>968-1001, 26aa linker, 738-760,<br>9aa Cter | DPEALKAIAKAAADSKFGAISSVLNDIFSRLDKVEAEVQIDRLITGRLIAVLAAAVAAA<br>AAGNVEEAAKYLKQFCTMYICGDSTECSNLLLQYGSFCEAIEAIAKYIAKGDLEKA<br>AKVAAEYAARSKFGAISSVLNDIFSRLDKVEAEVQIDRLITGRLIIIWAIAAAVAAAGK<br>NPEAAKYAAKACTMYICGDSTECSNLLLQYGSFCEVAKYFATAAEEGDAEKAAHE<br>ALKAAATSKFGAISSVLNDIFSRLDKVEAEVQIDRLITGRLAVAVIAIALAAAYIGDPKL<br>AEKLRKACTMYICGDSTECSNLLLQYGSFCKVAEYAAHA |
| IV | **17**<br>**(AEGIS4)** | 14aa Nter, 968-1001, 26aa design, 738-760, 28aa design,<br>968-1001, 26aa design, 738-760, 28aa design, 968-1001, 26aa design, 738-760, 9aa Cter | NEESHKKIAKIFKDSKFGAISSVLNDIFSRLDKVEAEVQIDRLITGRLAALLAIIIIAALK<br>GNPEEWLKYARQFCTMYICGDSTECSNLLLQYGSFCELLEELAKYAKQGNYEEA<br>AKRAWEIIKKSKFGAISSVLNDIFSRLDKVEAEVQIDRLITGRLELILAAIAFIVAAKGN<br>EEAAELLIRHCTMYICGDSTECSNLLLQYGSFCEAFEYLVQALKKGNVEEAAKKIA<br>KLLSESKFGAISSVLNDIFSRLDKVEAEVQIDRLITGRLAFIVIIVAAAIAIKGDEEVAK<br>ELKKYCTMYICGDSTECSNLLLQYGSFCEIAELARKG |
| | 18 | 14aa Nter, 968-1001, | NPEELKKVAELAKRSKFGAISSVLNDIFSRLDKVEAEVQIDRLITGRLAALVAILILAA |

| | | | |
|---|---|---|---|
| | | 26aa design, 738-760, 28aa design, 968-1001, 26aa design, 738-760, 28aa design, 968-1001, 26aa design, 738-760,<br>9aa Cter | KAGNPEEIIKYARQWCTMYICGDSTECSNLLLQYGSFCELLEYARKAIRQGNAEEV<br>ARLIAEIVKDSKFGAISSVLNDIFSRLDKVEAEVQIDRLITGRLIFIIAAAAIIIVLQGTEE<br>AAEIVRKICTMYICGDSTECSNLLLQYGSFCEIIELFLQALKKGDAEEAFKKALELIA<br>KSKFGAISSVLNDIFSRLDKVEAEVQIDRLITGRLAWAIIIAAALAVFWGDEELAKEA<br>KKYCTMYICGDSTECSNLLLQYGSFCEVAELARKG |
| IV | 19 | 14aa Nter, 968-1001, 26aa design, 738-760, 28aa design, 968-1001, 26aa design, 738-760, 28aa design, 968-1001, 26aa design, 738-760, 9aa Cter | NPEELRKIAKLVKDSKFGAISSVLNDIFSRLDKVEAEVQIDRLITGRLIALLAILIIAAIA<br>GNPEELLKYAKQLCTMYICGDSTECSNLLLQYGSFCEEVEIIARILAQGNVEEAAK<br>YAIEIIKKSKFGAISSVLNDIFSRLDKVEAEVQIDRLITGRLQFLKAIAIIALAFNGSEEA<br>VKLAKEACTMYICGDSTECSNLLLQYGSFCEEFELVEQAAKKGNLEEAIRKILELIS<br>KSKFGAISSVLNDIFSRLDKVEAEVQIDRLITGRLALAQAAIAAAALYVGDEEAAKEF<br>QKICTMYICGDSTECSNLLLQYGSFCEIAHYARKG |
| V | 20 | 22aa Nter, 979-1001(PP), 26aa design, 738-760, 28aa design, 968-1001, 26aa design, 738-760, 28aa design, 968-1001, 14aa Cter<br><br>*979-1001(PP) indicates that 979-1001 are native, except for 986K and 987V which were mutated to Proline | SWEEAEKIAQEIIEKIAKKEIKDIFSRLDPPEAEVQIDRLITGRLAALAAILAIIAYAGNP<br>EELVKYAKQACTMYICGDSTECSNLLLQYGSFCEVLELAIKALKQGNVEEAIRLAIE<br>AIKKSKFGAISSVLNDIFSRLDKVEAEVQIDRLITGRLILLLALALIAVAFNGSEEAVKI<br>AKEACTMYICGDSTECSNLLLQYGSFCEIAELALQAIKKGNVEEAARKILELVRKSK<br>FGAISSVLNDIFSRLDKVEAEVQIDRLITGRLAAELVAVAIAALYV |
| | 21 | 22aa Nter, | SAEEAIKYLEKLAEKLAKEYLRDIFSRLDPPEAEVQIDRLITLAIAILLAVIALIAYLGNF<br>EELQKKAEQYCTMYICGDSTECSNLLLQYGSFCEIAKYAVEFLKKGNVEEAARHLL |

| | | | |
|---|---|---|---|
| | | 979-998(PP), 29aa linker, 738-760, 28aa linker,<br>968-1001, 26aa linker, 738-760, 28aa linker,<br>968-1001, 14aa Cter | EAIKKSKFGAISSVLNDIFSRLDKVEAEVQIDRLITGRLIAAIAIALIALVFNGNEEAIEL<br>ALRICTMYICGDSTECSNLLLQYGSFCEAIKWALIAIRKGNYEEAAQHLKELKDTSK<br>FGAISSVLNDIFSRLDKVEAEVQIDRLITGRLAIKAIAIAIEKAYK |
| | 22 | 22aa Nter,<br>979-1001, 26aa linker, 738-760, 28aa linker,<br>968-1001, 26aa linker, 738-760, 28aa linker,<br>968-1001, 48aa Cter | SWEEALRIFQRLAEELAQKQAKDIFSRLDKVEAEVQIDRLITGRLLALAAILAIIAYAG<br>NPEELVKYAKQACTMYICGDSTECSNLLLQYGSFCEWAELAIKALKQGNVEEAIRL<br>AIEAIKRSKFGAISSVLNDIFSRLDKVEAEVQIDRLITGRLILILALALIAVAFNGSEEAV<br>KIARKACTMYICGDSTECSNLLLQYGSFCEILELALQAIKKGNVEEAARKILELIQKS<br>KFGAISSVLNDIFSRLDKVEAEVQIDRLITGRLAIALVAVAIAALYVGDEEAAKLLSKL<br>AQQAVKTEEYRKYIELIAKKAA |
| | 23 | 22aa Nter,<br>979-998(PP), 29aa linker, 738-760, 28aa linker,<br>968-1001, 26aa linker, 738-760, 28aa linker,<br>968-1001, 48aa Cter | TEEEALRLLERAAHELAQKKVEDIFSRLDPPEAEVQIDRLITIFIAFILAILIIAAIKGNP<br>EELLKYAKRACTMYICGDSTECSNLLLQYGSFCEAAEIIARILAQGNVEEAAKYAIEI<br>LKKSKFGAISSVLNDIFSRLDKVEAEVQIDRLITGRLLFIKAIAIIALAFNGSEEAVKLA<br>KEACTMYICGDSTECSNLLLQYGSFCEILELVEQAAKKGNLEEAIRKILELLSQSKF<br>GAISSVLNDIFSRLDKVEAEVQIDRLITGRLLAALAAIAAAALYVGDEEAAKEFSEIA<br>KRLIGDEEIRKWLEWAVKKAA |
| V | 24 | 22aa Nter,<br>979-998(PP), 29aa design, 738-760, 28aa design, 968-1001, 26aa design, 738-760, 28aa design,<br>968-1001, 48aa Cter | SAEEASKLALRFAHELAQKQAEDIFSRLDPPEAEVQIDRLITIFQAIILAVIALIAYLGN<br>FEELQKYAKRACTMYICGDSTECSNLLLQYGSFCEAAKYAVEFLKKGNVEEAARH<br>LLEAIKKSKFGAISSVLNDIFSRLDKVEAEVQIDRLITGRLAFFIAIALIALVFNGNEEAI<br>ELAKEACTMYICGDSTECSNLLLQYGSFCEIVKWALIAIRKGNYEEAAQHLAELVLK<br>SKFGAISSVLNDIFSRLDKVEAEVQIDRLITGRLAAIIIIAVAILAILGNEEAAKILIELLK<br>KGVGDEEIRKIAEEIIRKAS |

| | | | |
|---|---|---|---|
| | 25 | 22aa Nter,<br>979-998(PP), 29aa linker, 738-760, 28aa linker,<br>968-1001, 26aa linker, 738-760, 28aa linker,<br>968-1001, 48aa Cter | SAEEAIKIAERAAHEFARKYIEDIFSRLDPPEAEVQIDRLITIALAFIAAILILAAIKGDL<br>EELKKYAKKACTMYICGDSTECSNLLLQYGSFCEAAEHAIEYLKKGNAEEAAEHVL<br>KIIKKSKFGAISSVLNDIFSRLDKVEAEVQIDRLITGRLLAAKAVLALALAINASEEAV<br>ELAQRACTMYICGDSTECSNLLLQYGSFCEIFEYALKAIRKGNAEEAAKKILELLGK<br>SKFGAISSVLNDIFSRLDKVEAEVQIDRLITGRLAAILIALIAALALKGDEEAAKELSKI<br>AKKIAGDEEIRKWIELIVRKAA |
| V | 26 | 22aa Nter,<br>979-998(PP), 29aa design, 738-760, 28aa design, 968-1001, 26aa design, 738-760, 28aa design,<br>968-1001, 48aa Cter | SIEEAAKILERAAHEYIQKKAHDIFSRLDPPEAEVQIDRLITIALAFLLAIIIIAALKGNP<br>EEWLKYAKRACTMYICGDSTECSNLLLQYGSFCEAAEELIKYAKQGNYEEAAKRA<br>WEILKKSKFGAISSVLNDIFSRLDKVEAEVQIDRLITGRLLIILAAIAFIVAAKGNEEAA<br>ELLKKACTMYICGDSTECSNLLLQYGSFCEIAEYLVQALKKGNVEEAAKKIAKLLSQ<br>SKFGAISSVLNDIFSRLDKVEAEVQIDRLITGRLAAALIIVAAAIAIKGDEEVAKELSE<br>WAKRLAGDEEIRKWIELAFRKAA |
| | 27 | 22aa Nter,<br>979-998(PP), 29aa linker, 738-760, 28aa linker,<br>968-1001(disulfidize), 26aa linker, 738-760, 28aa linker,<br>968-1001(disulfidize), 48aa Cter | SIEEAAKILERAAHEYIQKKAHDIFSRLDPPEAEVQIDRLITIALAFLLAIIIIAALKGNP<br>EEWLKYAKRACTMYICGDSTECSNLLLQYGSFCEAAEELIKYAKQGNYEEAAKRA<br>WEILKKSKCGAISSVLNDIFSRLDKVEAEVQIDRLITCRLLIILAAIAFIVAAKGNEEAA<br>ELLKKACTMYICGDSTECSNLLLQYGSFCEIAEYLVQALKKGNVEEAAKKIAKLLSQ<br>SKCGAISSVLNDIFSRLDKVEAEVQIDRLITCRLAAALIIVAAAIAIKGDEEVAKELSE<br>WAKRLAGDEEIRKWIELAFRKAA |
| | 28 | 30aa Nter,<br>987-1001, 26aa linker, 738-760, 28aa linker, | NAEEALELAKVIKELAKKVAELAKRRATDEVEAEVQIDRLITGRLAILAAILAIIAYAGN<br>PEELVKYARKACTMYICGDSTECSNLLLQYGSFCEVIELAIKALKQGNVEEAIRLAI<br>EAIKRSKFGAISSVLNDIFSRLDKVEAEVQIDRLITGRLILILALALIAVAFNGSEEAVKI<br>AREACTMYICGDSTECSNLLLQYGSFCEVAELALQAIKKGNVEEAARKILELIKKSK |

| | | | |
|---|---|---|---|
| | | 968-1001, 26aa linker, 738-760, 28aa linker,<br>968-1001, 57aa Cter | FGAISSVLNDIFSRLDKVEAEVQIDRLITGRLAIALVAVAIAALYVGDEEAAKLLEKYI<br>QEIIEALKRIAKDDELELRIFELAQQLARG |

**Supplementary table 5:** Comparison of losses of binding relative to WT for different epitope targeting antibodies (c.f. **Fig 5E**). Please note that Fig. 5E effectively plots populations of bound antibodies normalized by expression level of the target: Values are mean antibody binding populations normalized to expression of spike variant (n=3) (see *Materials and Methods)*. Hence, the measurements must be *logged* to obtain the relevant energies given in the table below. Energy values are in units of $kT_{room}$ (1 $kT_{room}$ = 0.592 kcal/mol).

Epistasis ($-ε$) relative to WT is given by: $-ε = (\ln(WT)-\ln(6P)) - [(\ln(WT)-\ln(2P)) + (\ln(WT)-\ln(KV4P))]$. Because of the subtractions used here, KV-4P is written as KV4P to avoid confusion.

A positive value of (2P−KV4P) indicates that KV4P-mediated allosteric masking has a greater effect (reduction) on antibody binding than the 2P sequence mutations, whereas a negative value indicates a greater effect of the direct 2P mutations. Comparing direct to allosteric masking is relevant for antibodies with epitopes in the E1/E2 region (or on one of the 4P locations). For the other antibodies, we simply denote a dash to avoid confusion.

For epistasis ($-ε$), a positive value indicates that the effect of the 6P mutations on antibody binding relative to WT is greater than the sum of the individual effects of 2P and KV4P, whereas a negative value indicates that the summed effects of 2P and KV4P are greater than the effect observed for 6P.

| **Antibody** | **WT (kT)** | **2P (kT)** | **6P (kT)** | **KV4P (kT)** | **WT-2P* (kT)** | **WT-KV4P* (kT)** | **2P-KV4P* (kT)** | **WT-6P* (kT)** | **Epistasis* (kT)** |
|---|---|---|---|---|---|---|---|---|---|
| **LY-CoV1404** | 0.93 | 0.89 | 0.58 | 0.47 | 0.04 | 0.45 | – | 0.35 | -0.15 |
| **T01KHu**** | -2.27 | -1.89 | -1.54 | -1.74 | -0.38 | -0.53 | – | -0.73 | -0.18 |
| **GT263** | 0.53 | 0.15 | -0.20 | 0.19 | 0.38 | 0.34 | – | 0.73 | 0.02 |
| **1A9** | -0.98 | -0.80 | -1.14 | -1.09 | -0.18 | 0.11 | – | 0.17 | -0.23 † |
| **AEGIS4** | -0.04 | -0.38 | -1.06 | -1.37 | 0.34 | 1.33 | 0.99 | 1.02 | -0.65 |
| **AEGIS13** | -0.99 | -1.39 | -2.02 | -1.88 | 0.40 | 0.89 | 0.49 | 1.02 | -0.27 |
| **RAY53*** | -1.52 | 0.67 | -0.05 | -1.93 | 2.20 | 0.73 | -1.47 | 2.60 | -4.39 |

*Because RAY53 was raised to the 2P mutant rather than the WT, for this variant only, the labels must be appropriately permuted: ln(WT)-ln(2P) → ln( 2P)-ln(WT); ln(WT)-ln(KV4P) → ln(2P)-ln(6P); ln(2P)-ln(KV4P) → ln(WT)-ln(6P); ln(WT)-ln(6P) → ln(2P)-ln(KV4P); -ε = (ln(2P)-ln(KV4P)) - [(ln(2P)-ln(WT)) + (ln(2P)-ln(6P))]. For all other antibodies, the column headings have their literal meaning.

**For antibody T01KHu, the effects of prolines stabilizing the prefusion conformation increase binding to the epitope on the RBD. Specifically for this antibody then, epistasis is treated as +ε = (ln(6P)-ln(WT)) - [(ln(2P)-ln(WT)) + (ln(KV4P)-ln(WT))]. Here too then, the mutations exhibit negative epistasis.

† For antibody 1A9 the effects of 2P and KV4P are in opposite directions, making the assignment of the sign of the expected change ambiguous. For this antibody, we take the larger of the two changes to be the direction of the total expected change. In this case, that would be the direction of 2P-WT. As well, the error bars on technical replicates support 2P as having higher statistical significance.

For these reasons, we expect an increasing trend for the sum of the mutations. Epistasis is thus treated as +ε = (ln(6P)-ln(WT)) - [(ln(2P)-ln(WT)) + (ln(KV4P)-ln(WT))]. This antibody thus exhibits negative epistasis.

### Supplementary data 1: Estimating the variance in the neutralization free energies

We use a tractable model where the neutralization efficacy $N(C)$ vs. total concentration $C$ of the polyclonal distribution of antibodies can be written as a sum of neutralization functions due to the individual monoclonal antibodies (mAbs), each with its own neutralization weight $p_i$ , fractional composition $f_i$ of the total concentration $C$, concentration within the polyclonal $C_i = f_i C$ and Hill function vs. concentration:

$$N(C) = \sum_i p_i H_i\left(C_i\right) = \sum_i p_i \frac{\left(f_i C\right)^{h_i}}{\left(f_i C\right)^{h_i} + \left(IC_{50,i}\right)^{h_i}} = \sum_i p_i \frac{1}{1 + \left(\frac{IC_{50,i}}{f_i C}\right)^{h_i}} = \sum_i p_i \frac{1}{1 + e^{-h_i\left(x - \theta_i\right)}} \equiv \sum_i p_i H_i(x) \tag{S1}$$

The condition for $N(C) \to 1$ as $C \to \infty$ (full neutralization) means that $\sum_i p_i = 1$. The condition for the total pAb concentration to be $C$ means that $\sum_i C_i = C$, or $\sum_i f_i = 1$. In equation (1), $h_i$ is the Hill coefficient giving the steepness of each mAb curve contributing to the polyclonal, $x = \ln C$, and $\theta_i = \ln\left(\frac{IC_{50,i}}{f_i}\right)$ gives the midpoint of the logistic function for each mAb, where its contribution to $N(C)$ is $p_i/2$. Because $x$ and $\theta_i$ always appear as a difference of logs, the arguments of the logs can be treated as in dimensionless by dividing both arguments by $(1M)$, for example.

It is a worthwhile exercise to imagine, for example, a polyclonal containing $n$ mAbs, having a gaussian distribution of midpoints $\theta_i$ and a gaussian distribution of $p_i$ subject to the constraint $\sum_{i=1}^{n} p_i = 1$, and to examine numerically what the resulting neutralization curve $N(C)$ looks like. The $N(C)$ curves below are for $n = 1$ (one mAb), $n = 5$, $n = 10$, and $n = 30$. In each case the mAb Hill coefficient was taken to be $h_i = 1.5$.

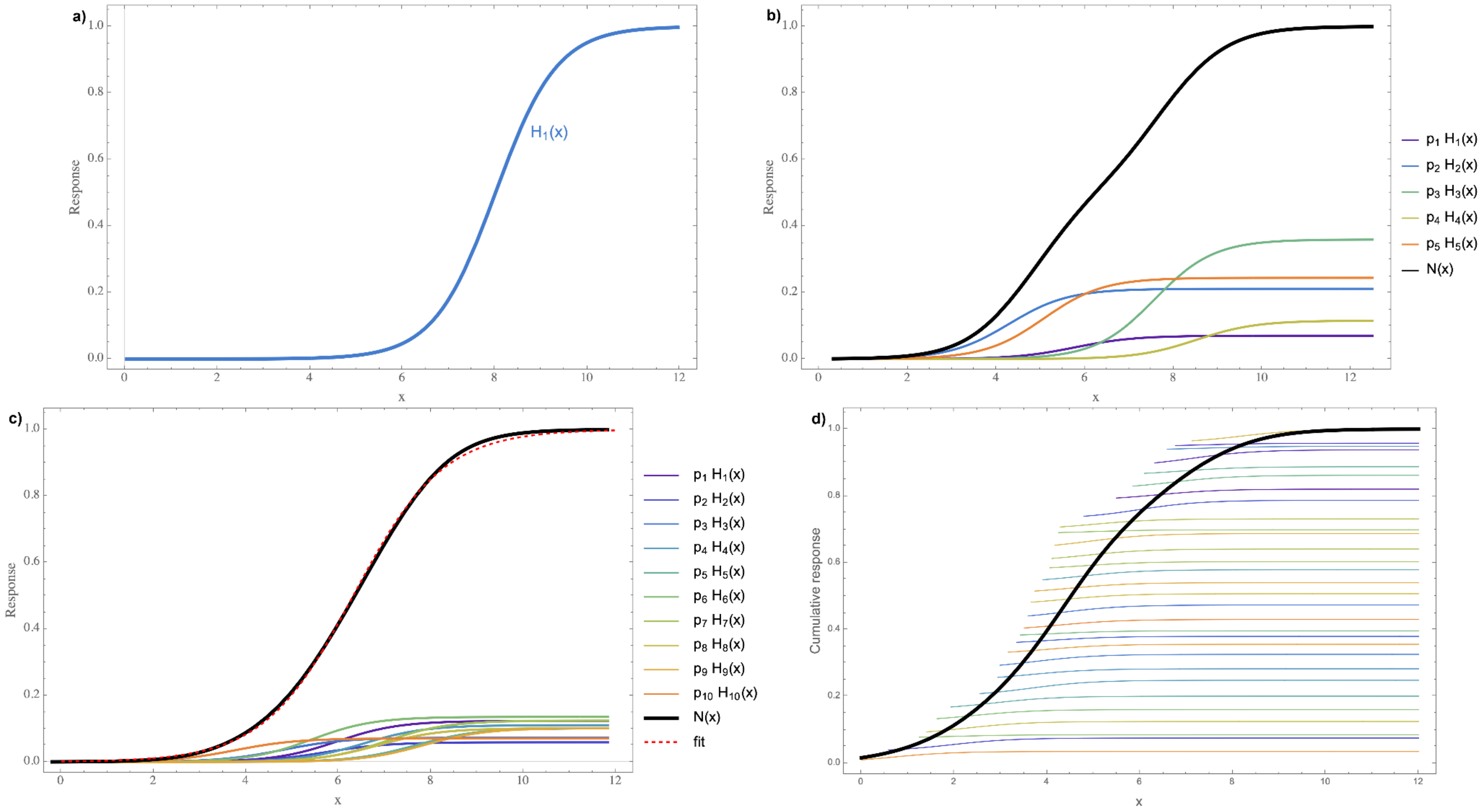

In the figure (b-d) above, we can see that as more monoclonal neutralization curves are added, the resulting polyclonal neutralization curve begins to emerge as an effective logistic function, having the same sigmoidal form but with a lower effective Hill coefficient $h_{eff}$ and a midpoint $\overline{\theta}$ given by the p-weighted average of the monoclonal contributions:

$$N(x) = \frac{1}{1 + e^{-h_{eff}(x - \bar{\theta})}} \tag{S2}$$

In panel (c), the red dashed curve is a logistic best-fit curve to the resulting sum in Eq. (S1). The fit is very good even though only 10 mAb curves have been added. The resulting value for $\overline{\theta} = 6.32$, which is very close to the $p$-weighted average of $\theta$, $\sum_{i} p_i \theta_i = 6.29$. The resulting best-fit value for the Hill coefficient is $h_{eff} = 1.04$, which is smaller than the mAb Hill coefficient of $1.5$.

The smooth nature of the empirically observed polyclonal neutralization curve implies that there are a moderate to large number of mAb components adding in small increments to yield the resulting smooth neutralization function. This can be seen in panel (d) above, where 30 mAb components are added to give the resulting polyclonal. The individual neutralization curves are shifted vertically so that each neutralization curve starts at the ordinate of the max neutralization of all the monoclonals with $IC_{50}$ values smaller than it. I.e. they are shifted to indicate the order in which they contribute to the total sum of the neutralization. The resulting neutralization curve can thus loosely be thought of as a kind of “staircase” of incremental monoclonal neutralization responses having a broad distribution of $IC_{50}$ values or individual midpoints. Note as well how the staircase consists of roughly equal steps. This is because of the constraint that the neutralization weights $p_i$ must sum to unity, $\sum_{i=1}^{n} p_i = 1$. Therefore, variance in $p_i$ cannot have arbitrary values but must decrease to zero as the number of antibodies becomes large. We discuss this further below.

The logistic curve parameters $h_{eff}$ and $\overline{\theta}$ depend on the individual $h_i$ values and the distribution of $\theta_i$ values. We derive this relation below.

Because $N(x)$ ranges from 0 to 1 as x is increased, it exhibits the formal properties of a cumulative distribution, including the first and second moments. The mean and variance of the logistical distribution $1/\left(1 + e^{-z}\right)$ are 0 and $\pi^2/3$, respectively. Therefore, the mean and variance of each mAb Hill function, $H_i(x)$, is determined from $z \equiv h_i(x - \theta_i)$ as

$$\langle x \rangle_i = \langle z \rangle / h_i + \theta_i = \theta_i$$

$$\langle (x - \theta_i)^2 \rangle_i = \frac{1}{h_i^2} \langle z^2 \rangle = \frac{\pi^2}{3 h_i^2}$$

Likewise, for the polyclonal, $\langle x \rangle = \overline{\theta}$ and $\langle (x - \overline{\theta})^2 \rangle = \pi^2/(3 h_{eff}^2)$ .

To relate relate the Hill coefficients of the polyclonal to the individual monoclonals, we find the probability that the variable $X = \frac{z}{h_I} + \theta_I \leq x$. The subscript $I$ is a discrete random variable labeling the monoclonal species. The probability that $X \leq x$ is given by:

$$P(X \leq x) = \sum_i P(I = i)P(X \leq x|I = i) = \sum_i p_i H_i(x)$$

The average value (or expectation value) of $x$ is then

$$\langle x \rangle = \sum_i p_i \langle x \rangle_i = \sum_i p_i \theta_i = \overline{\theta}$$

and the variance of $x$, $Var_p[x]$, is

$$\langle (x - \overline{\theta})^2 \rangle = \langle x^2 \rangle - 2\,\overline{\theta}\,\langle x \rangle + \overline{\theta}^2$$

or

$$\frac{\pi^2}{3\,h_{eff}^2} = \sum_i p_i \langle x^2 \rangle_i - \overline{\theta}^2 = \sum_i p_i \left( \frac{\pi^2}{3h_i^2} + \theta_i^2 \right) - \overline{\theta}^2 = \frac{\pi^2}{3} \sum_i \frac{p_i}{h_i^2} + Var_p[\theta]$$

(S3)

where $Var_p(\theta)$ is the variance of $\theta$:

$Var_p[\theta] = \sum_i p_i \left( \theta_i - \overline{\theta} \right)^2$, where $\theta_i = \ln\left( \frac{IC_{50,i}}{f_i} \right)$.

The first term on the right side of Eq. (S3) is proportional to the expectation value of $1/h_i^2$ , so define $\frac{1}{h_0^2} \equiv \langle \frac{1}{h^2} \rangle_p = E_p\left[ \frac{1}{h^2} \right]$. Then,

$$Var_p[x] = \frac{\pi^2}{3\,h_{eff}^2} = \frac{\pi^2}{3\,h_0^2} + Var_p[\theta] \,.$$

We can relate the variance in $\theta_i$ to the variance in neutralization free energies, by letting $IC_{50,i} = K_{D,i}$ , the effective dissociation constant for the binding of antibody $i$, assuming that all binding antibodies either have the ability to neutralize the virus at sufficiently high concentration, or they do not neutralize at all and are thus irrelevant. Using the relationship between the effective dissociation constant and the neutralization potency free energy: $\frac{\Delta G_i^{neut}}{kT} = \ln K_{D,i} - \ln C^0 = \theta_i + \ln f_i - \ln C^0$, we can write the variance in $\theta$ as:

$$Var_p[\theta] = \frac{Var_p\left[\Delta G^{neut}\right]}{(kT)^2} + Var_p[\ln f] \,. \qquad \text{(S4)}$$

If the fraction $f_i$ of the pAb comprising antibody $i$ is correlated with its binding and neutralization free energy $\Delta G_i^{neut}$, a covariance term must be added: $-\frac{2}{kT} Cov[\Delta G_i^{neut}, \ln f_i]$ . To estimate the variance in neutralization free energies of the mAbs in the polyclonal, we neglect this potential effect, and we estimate the variance in $\ln f_i$ by calculating it for several distributions.

### Estimating the term $Var_p[\ln f]$

In this somewhat technical section, we estimate the term $Var_p[\ln f]$ in Eq. (S4). The TLDR version is that the variance in neutralization weights $p_i$ is negligible for most distributions of $p_i$ because of the constraint $\sum_{i=1}^{n} p_i = 1$, so $p_i$ can be set to $1/n$.

However, noting $f_i$ is logged in Eq. (S4), even though the fractional composition $f_i$ of mAb $i$ also obeys $\sum_{i=1}^{n} f_i = 1$, the variance of $\ln f$ does not go to zero in the limit of a large number of mAb constituents, but approaches a finite number of order unity.

As mentioned above, because the polyclonal neutralization curve is smooth and has a logistic form, the number of mAbs $n$ must be a moderate to large number with diverse $IC_{50,i}$ values, so the $f_i$ values constitute small but non-negligible fractions (panel (d) in the above figure).

If $w_1, \ldots, w_n$ are independent, identically distributed random variables, and we define the sum $S_n = \sum_{i=1}^{n} w_i$ , then $f_i = \frac{w_i}{S_n}$ are independent, identically distributed fractions that sum to unity. Taking the log and averaging, we have $\langle \ln f \rangle_p = \sum_{i=1}^{n} p_i \ln f_i = \langle \ln w \rangle_p - \ln S_n$ , and $\ln f_i - \langle \ln f \rangle_p = \ln w_i - \langle \ln w \rangle_p$ , so the variances of $\ln f$ and $\ln w$ are equal: $Var_p[\ln f] = Var_p[\ln w]$. We could assume a distribution for $p_i$ subject to the constraint that $\sum_{i=1}^{n} p_i = 1$, but (in contrast to the situation for $\ln f$), because of the constraint $\sum_{i=1}^{n} p_i = 1$, the variance $\langle (p - \langle p \rangle)^2 \rangle \to 0$ as the number of mAbs $n \to \infty$. So, in the absence of further empirical information, it will suffice to let $p_i = 1/n$, noting that differences in mAb efficacy will still exist due to the differing abundances $f_i$, and the differing binding affinities through $\theta_i$ .

The finite $n$ mean of $\ln w_i$ is given by $\overline{\ln w_n} = \frac{1}{n}\sum\limits_{i=1}^{n} \ln w_i$ , and the finite $n$ variance of $\ln w_i$ is given by $Var_n[\ln w] \equiv \frac{1}{n}\sum\limits_{i=1}^{n} \left(\ln w_i - \overline{\ln w_n}\right)^2 = \frac{1}{n}\sum\limits_{i} \left(\ln w_i\right)^2 - \left(\overline{\ln w_n}\right)^2$. Let the ($n \to \infty$) expectation value $E[\ln w] \equiv \mu$ , and let the variance $Var[\ln w] \equiv \tau^2$. The expectation value of the first term in $Var_n[\ln w]$ is then $E\left[\frac{1}{n}\sum\limits_{i} \left(\ln w_i\right)^2\right] = E\left[(\ln w)^2\right] = \tau^2 + \mu^2$.

The expectation value of the 2nd term demands more care:

$$E\left[\left(\overline{\ln w_n}\right)^2\right] = \frac{1}{n^2}\sum_{i,j=1}^{n} E\left[\ln w_i \ln w_j\right] = \frac{1}{n^2}\sum_{i \neq j}^{n} E\left[\ln w_i\right]E\left[\ln w_j\right] + \frac{1}{n^2}\sum_{i=1}^{n} E\left[\left(\ln w_i\right)^2\right] = \frac{n(n-1)}{n^2}\mu^2 + \frac{n}{n^2}\left(\tau^2 + \mu^2\right) = \mu^2 + \frac{1}{n}\tau^2 .$$

So that the expectation value of the finite $n$ variance of $\ln f$ is given then by:

$$E\left[Var_p[\ln f]\right] = E\left[Var_p[\ln w]\right] = E\left[Var_n[\ln w]\right] = \frac{(n-1)}{n} \tau^2 .$$

As an example distribution, consider $w_i$ distributed uniformly on $[0, 1]$, $w_i \sim Uniform(0, 1)$, and $f_i = w_i / \sum\limits_{i=1}^{n} w_i$ as above. The variance of $\ln w$ is $1$, so $E\left[Var_p[\ln f]\right] = \frac{(n-1)}{n}$. Since we assume $n \approx 10^2$ or more relevant antibodies, this variance is $\approx 1$.

As another example distribution, again let $f_i = w_i / \sum\limits_{i=1}^{n} w_i$, but now where $w_i$ are exponentially distributed, $w_i \sim e^{-w_i}$. This gives a distribution of $w_i$ that is uniformly distributed on the simplex $w_i > 0, \sum\limits_{i=1}^{n} w_i = 1$. A heuristic way to see this is from the joint probability distribution of $n$ variables: $P(w_1, \cdots, w_n) \sim \prod\limits_{i=1}^{n} e^{-w_i} \sim e^{-\sum\limits_{i=1}^{n} w_i}$, which, because of the constraint $\sum\limits_{i=1}^{n} w_i = 1$, is constant on this manifold. The expectation of $\ln w$ for this distribution is $E[\ln w] = \int\limits_{0}^{\infty} e^{-w} \ln w \, dw = -\gamma$, where $\gamma$ is Euler’s constant $\approx 0.5772$, while the expectation of $(\ln w)^2$ for this distribution is $E\left[(\ln w)^2\right] = \int\limits_{0}^{\infty} e^{-w} (\ln w)^2 \, dw = \gamma^2 + \frac{\pi^2}{6}$. For this distribution then the expectation value of the finite $n$ variance of $\ln f$ is given then by:

$$E\left[Var_p[\ln f]\right] = E\left[Var_n[\ln w]\right] = \frac{(n-1)}{n}\frac{\pi^2}{6} \approx \frac{\pi^2}{6} \approx 1.645.$$

For both of the above distributions, we obtain a number of order unity for the variance of $\ln f$.

### The variance in neutralization free energies

We had above that $\frac{Var_p[\Delta G^{neut}]}{(kT)^2} = Var_p[\theta] - Var_p[\ln f]$ , where the variance in $\theta$ is related to the Hill coefficients of the mAb and pAb neutralization curves: $Var_p[\theta] = \frac{\pi^2}{3}\left(\frac{1}{h_{eff}^2} - \frac{1}{h_0^2}\right)$. Putting these together gives our final relation:

$$\frac{Var_p[\Delta G^{neut}]}{(kT)^2} = \frac{\pi^2}{3}\left(\frac{1}{h_{eff}^2} - \frac{1}{h_0^2}\right) - Var_p[\ln f] \tag{S5}$$

### Supplementary Data 2: Binding and expression cell surface display analysis

As mentioned in the methods, the signals due to the antibodies labelling expression $E$ and binding $B$ are proportional to the amount of expressed spike protamers $N$ as $E = k_E N$ and $B = k_B \nu_{ep} N f$, where $k_E$ and $k_B$ are proportionality constants, $\nu_{ep}$ is the effective number of available epitopes per protamer, and $f$ is the fraction of protamers bound by the primary antibody at concentration $[Ab]$ and detected by the secondary Ab. It is assumed in the assay that the secondary antibodies are introduced at a saturating concentration so that every primary is bound by a secondary. Then the fraction of antibodies bound is given by a Langmuir binding isotherm: $f = [Ab]/\left([Ab] + K_d\right)$, where $K_d$ is the dissociation constant. $K_d$ depends on both the primary antibody and the spike construct probed. The maximum binding intensity for a given antibody class (e.g. human+anti-human) is when $f = 1$, or $B_{max} = k_B \nu_{ep} N$. The binding per expression ratio,

$$\rho \equiv \frac{B}{E} = \frac{k_B \nu_{ep} f}{k_E} = \frac{k_B}{k_E} \nu_{ep} \frac{[Ab]}{[Ab]+K_d} \tag{S6}$$

is independent of $N$, and has a maximum $\rho_{max} = \frac{k_B}{k_E} \nu_{ep}$ , so we can write $\rho = \rho_{max} f = \rho_{max} [Ab]/\left([Ab] + K_d\right)$. This equation can be inverted to express the dissociation constant in terms of the antibody concentration $[Ab]$, the observed binding per expression $\rho$, and $\rho_{max}$:

$$K_d = [Ab]\frac{1-f}{f} = [Ab]\left(\frac{\rho_{max}}{\rho} - 1\right). \tag{S7}$$

In equation (S7), $[Ab]$ is known from the amount of antibody introduced, which is the same ($1\ \mu g/mL = 6.67\ nM$ for an IgG) for all cases. $\rho$ is a measured quantity for each construct and antibody, so a separate measurement of $K_d$ allows $\rho_{max}$ to be determined.

For example, for RAY53 binding to WT (non-proline-stabilized) SARS-CoV-2 spike, $K_d \approx 100\ nM$ based on binding of RAY53 to spike displayed on Expi293 cells (Silva, et al. 2023; Ref. [53] in main text). At the antibody concentration in the assay ($[Ab] = 6.67\ nM$), this gives a fractional occupancy of only about 6%: $f \approx 0.0625$. This is consistent with the fact that RAY53 was raised as an Ab against a 2P variant of MERS-CoV. For RAY53, the binding to per spike expression is measured to be $\rho = B/E\ (WT) = 0.202$, so $\rho_{max}$ is then given by $\rho_{max} = \rho/f = 3.234$. This is the predicted maximum possible binding per expression.

With $\rho_{max}$ now known, a measurement of $\rho$ for each construct (2P, 6P, KV-4P…) determines $K_d$ for that construct from equation (S7). The values of $K_d$ obtained this way for RAY53 are plotted in Supplementary Figure 6I, under the assumption that $\rho_{max}$, or equivalently the effective number of epitopes $\nu_{ep}$, is unchanged across constructs. Another concentration of $[Ab]$ would allow for testing this assumption, however one might then simply titrate $[Ab]$ and determine $K_d$ directly.

The extent of the variation of $\nu_{ep}$ across constructs may in fact be obtained for LyCoV-1404, using its known value of $K_d = 74.5\ pM$ for hexapro (6P) spike (Westendorf et al. 2022; Ref. [69] in main text). $K_d$ was obtained in these experiments using SPR which requires prefusion stabilized spike. With such a small $K_d$, the fractional occupancy is nearly unity: $f = [Ab]/\left([Ab] + K_d\right) \approx 99\%$. Taking the value of $\rho = B/E = 1.839$ for LyCoV-1404 on 6P spike gives $\rho_{max} = \rho/f = 1.86$. However $\rho_{WT} = 2.70$, for example. This means that there must be a different $\rho_{max}$ and thus a different effective number of accessible epitopes in each construct ($\rho_{max} = \frac{k_B}{k_E}\nu_{ep}$). In fact, with $f \approx 1$, $\rho = \frac{B}{E} \approx \frac{k_B}{k_E}\nu_{ep}$ for all constructs, and the variation in $B/E$ is dominated by the variation in the effective number of accessible epitopes $\nu_{ep}$. Considering the series WT, 2P, 6P, and KV-4P, we can thus find the relative values of $\nu_{ep}$ by taking ratios of $\rho$ for each construct relative to WT. This gives the relative values of $\nu_{ep}$ in Supplementary Figure 6H.

The red-shaded bars below the values of $K_d$ in Supplementary Figure 6I indicate the variation in $K_d$ if the available epitopes for RAY53 spanned a similar range as was observed in Ly-CoV1404, namely $0.6 \leq \nu_{ep} \leq 1.0$. There is a minimum epitope accessibility with full occupancy ($f = 1$) for 2P and 3P, which is $\nu_{min}(2P) = 0.63$ and $\nu_{min}(3P) = 0.65$. The other weaker-binding constructs are more robust to this accessibility variation. The overall U-shape of RAY53 binding is robust to this source of uncertainty: RAY53 binds the 2P/3P spike far better than WT or KV-4P because of affinity to the epitope, consistent with it having been raised against 2P-stabilized MERS-CoV immunogen. The 6P variant is evidently penalized allosterically by non-local proline mutations limiting accessibility to the S2 epitope; its range in $\nu_{ep}$ is potentially relevant. A reduced accessibility improves agreement with the binding results for 3A3 in Supplementary Figure 6I.
